# Excretion kernels, structural symmetries and practical identifiability of asymptomatic transmission in environmental cholera models

**DOI:** 10.64898/2026.12.17.774901

**Authors:** Myriam Djoukwe Tapi, Samuel Bowong, Jules Brice Tchatchueng-Mbougua

## Abstract

Models of cholera and waterborne infections routinely include asymptomatic carriers and multiple aquatic pathogen states, yet what clinical surveillance identifies about these hidden compartments remains unclear. We analyse a cholera model coupling parallel asymptomatic and symptomatic classes with two aquatic states, alongside waning immunity, resuscitation, residual downstream infectivity, and direct transmission. Rewriting the core via its excretion-reservoir kernel *g* = *e*^*−c·*^*\*k* yields four results under unknown reporting *p*. First, for distinct exit rates *a*_*A*_≠ *a*_*S*_, reported incidence *pj*_*S*_ cannot identify the asymptomatic fraction 1 *− θ* or separate asymptomatic carriage from biphasic shedding in an all-symptomatic population. Second, although *pj*_*S*_ fixes ℛ_0_ globally across a four-to-one discrete fibre of positive pole permutations for the shedding share *w*_*A*_, Fisher information, profile likelihoods, and Negative Binomial Monte Carlo (*M* = 300) show that only early growth *r*_eff_ is robust, ℛ_eff_(0) depends on the generation interval, and ℛ_0_ and *w*_*A*_ remain flat. Third, waning immunity identifies (*θ, γ*_*S*_, *δ, ω*) structurally; five-year seasonal profiles constrain *ω* ([0.84, 1.14] *ω*_true_) while *θ* and *δ* stay flat. Fourth, regional and district Cameroonian outbreaks confirm flat *w*_*A*_ likelihoods (log-likelihood gain *<* 0.01), whereas longitudinal seroprevalence *R/N* with demographic anchors lifts human symmetries.

## 1 Introduction

Cholera transmission links human infection to bacterial persistence in aquatic reservoirs [1, 2]. Mechanistic models frequently add asymptomatic human carriers [3] and multiple aquatic bacterial states representing hyperinfectivity, environmental attenuation, dormancy, or viable-but-nonculturable (VBNC) phenotypes [4, 5, 6, 7]. In endemic settings such as Cameroon, spatial heterogeneity [8], persistent genomic lineages [9], and substantial under-reporting of mild or inapparent infections [10] motivate such extensions, yet routine surveillance provides primarily noisy, weekly aggregated, under-reported counts of symptomatic cases.

Two landmark waterborne-disease identifiability studies set the context for our analysis. Eisenberg, Robertson, and Tien [11] analysed structural and practical identifiability of the single-infected-class SIWR waterborne model with direct and indirect pathways, showing that environmental scaling creates structural symmetries unless reservoir concentrations are calibrated or combined with demographic scale information. Lee et al. [12] examined model distinguishability across alternative cholera transmission and immunity mechanisms, showing that distinct mechanistic hypotheses can produce nearly indistinguishable outbreak curves from case counts alone. Complementarily, Wallinga and Lipsitch [13] showed that translating an early epidemic growth rate *r* into a reproduction number depends sensitively on the assumed generation-interval distribution, while several authors emphasized that next-generation matrix conventions alter the numerical scale of ℛ_0_ without changing the threshold at unity [2, 14, 15].

What remains unestablished in [11, 12] is how *parallel asymptomatic and symptomatic human classes* interact with a two-state aquatic submodel under an unknown reporting fraction *p*. Here we address a focused question: *What can clinical case surveillance and complementary environmental or serological data reveal about asymptomatic cholera transmission and aquatic bacterial states, both structurally (from noiseless trajectories) and practically (from realistic noisy outbreak data)?*

Our contribution extends [11, 12] along four axes:

1. **Parallel asymptomatic structure, biphasic equivalence, and short-cycle pathways:** Under unknown reporting *p* ∈(0, 1], reported incidence *y*_1_(*t*) = *p j*_*S*_(*t*) cannot identify the asymptomatic fraction 1 −*θ*. Using the two-exponential excretion kernel *k*(*τ*) and linear compartmental realization theory [16, 17], we prove for both *a*_*A*_ *> a*_*S*_ and *a*_*A*_ *< a*_*S*_ that clinical incidence and environmental concentrations cannot distinguish parallel asymptomatic carriers from two-stage biphasic shedding within an all-symptomatic population, an equivalence preserved at low contamination under direct human-to-human transmission and broken by serological measurements of *R*.
2. **Exact four-to-one pole multiplicity and practical separation of** ℛ_0_, **conditional** ℛ_eff_(0), **and** *r*_eff_: Reformulating the observable core yields a closed four-state system and rational transfer function *ĝ*_obs_ (*s*). We prove that every generic parameter vector admits an *exact four-to-one discrete fibre* of positive pole permutations, across both fast and persistent aquatic reservoirs, producing identical nonlinear incidence trajectories *y*_1_(*t*) and leaving ℛ_0_ and ℛ_eff_(0) globally invariant while rendering *w*_*A*_ only locally identifiable. Practically, Fisher information, continuation profile likelihoods [18], and Negative Binomial Monte Carlo (*M* = 300) analyses show that only *r*_eff_ is robust without generation-interval assumptions, ℛ_eff_(0) is constrained only *conditionally* on (*c, a*_*A*_, *a*_*S*_) [13], and ℛ_0_ and *w*_*A*_ exhibit flat profiles.
3. **Feedback boundaries of downstream neutrality:** Whereas an irreversible non-infectious bacterial pool *B*_*nv*_ is dynamically neutral, waning immunity (*ωR*→ *S*) makes (*θ, γ*_*S*_, *δ, ω*) structurally identifiable from *p j*_*S*_; over multi-wave seasonal series (*ωT >* 1), both Cramér–Rao bounds and five-year nonlinear continuation profiles confirm that *ω* becomes estimable ([0.84, 1.14] *ω*_true_) while *θ* and *δ* remain practically flat. Symmetrically, bacterial resuscitation (*νB*_*nv*_ → *B*_*v*_) and residual downstream infectivity break neutrality and increase ℛ_0_, yet leave bacterial rates structurally non-identifiable under *O*_1_ and *O*_2_.
4. **Observation decision maps and multi-scale Cameroonian illustration:** Decision tables comparing uncalibrated versus calibrated water assays, seroprevalence proportions *R/N*, and demographic anchors (*p, N* (0), Λ) specify which measurements lift each symmetry. Empirical fits across two Cameroonian cholera outbreaks, evaluated both regionally (Centre 2023 and Far North 2014) and within their dominant focal health districts (Djoungolo and Mogodé) to rule out spatial aggregation artifacts, yield virtually identical likelihoods with or without *w*_*A*_ (ΔNLL *<* 0.01).

Although formulated for *Vibrio cholerae*, the excretion–reservoir kernel *g* = *e*^*−c·*^ \**k*, discrete pole-permutation fibre, and multi-stream observability hierarchy apply broadly across environmentally mediated and waterborne pathogens, such as *Salmonella* Typhi, norovirus, enteroviruses tracked via wastewater surveillance, and leptospirosis, wherever asymptomatic carriage coexists with multi-state environmental persistence. Section 2 formulates the model and summarizes its threshold dynamics (with complete proofs, dynamical illustrations, elasticities, and focal-district fits in Electronic Supplementary Material S1). Section 3 analyses downstream neutrality, feedback extensions, excretion kernels, and biphasic equivalence; Section 4 establishes structural symmetries and exact pole multiplicity across *O* _1_– *O*_4_; Section 5 presents growth-rate bias, practical identifiability, and multi-wave waning-immunity profiles; Section 6 analyses two Cameroonian outbreaks (protocols in Appendix A); and Sections 7–8 synthesize implications and operational guidelines.

## 2 Model formulation and summary of threshold dynamics

### 2.1 Compartmental structure, equations, and feedback extensions

We consider a homogeneous human population *N* (*t*) = *S*(*t*)+*I*_*A*_(*t*)+*I*_*S*_(*t*)+*R*(*t*) comprising susceptible (*S*), asymptomatic infectious (*I*_*A*_), symptomatic infectious (*I*_*S*_), and recovered (*R*) individuals, coupled to two aquatic bacterial compartments, *B*_*v*_(*t*) (infectious) and *B*_*nv*_(*t*) (non-infectious downstream). Two-state environmental submodels represent transitions between hyperinfectious and lower-infectivity ambient vibrios [4, 5], or between active culturable cells and dormant/VBNC states [6, 7]. Our baseline examines the limiting case in which *B*_*nv*_ has negligible infectivity and zero resuscitation (*ν* = 0), acting as an irreversible sink of *B*_*v*_, and we contrast it against two feedback extensions: waning immunity (*ωR*→ *S, ω >* 0) and bacterial resuscitation (*νB*_*nv*_ →*B*_*v*_, *ν >* 0).

The baseline autonomous model rests on assumptions (A1)–(A10):

(A1) Susceptibles enter at constant rate Λ and die naturally at rate *µ*.

(A2) Infection follows a Holling type II environmental response *λ*(*B*_*v*_) = *βB*_*v*_*/*(*K* + *B*_*v*_), with *β, K >* 0. (A3) A fraction *θ*∈ (0, 1) of incident infections is symptomatic (*I*_*S*_); the remainder 1 −*θ* is asymptomatic (*I*_*A*_).

(A4) Asymptomatic individuals recover at rate *γ*_*A*_ and die naturally at rate *µ*.

(A5) Symptomatic individuals recover at rate *γ*_*S*_, die naturally at rate *µ*, and suffer cholera-induced mortality at rate *δ*.

(A6) In the baseline model, immunity is permanent (*ω* = 0); temporary immunity (*ωR*→ *S, ω >* 0) is analysed in Sections 3.1, 4.3, and 5.2.

(A7) Infected hosts shed into *B*_*v*_ at effective rates *ξ*_*A*_ and *ξ*_*S*_.

(A8) Bacteria leave *B*_*v*_ via clearance at rate *η* or conversion into *B*_*nv*_ at rate *ρ*.

(A9) In the baseline model, *B*_*nv*_ decays at rate *η*_*nv*_ without resuscitation (*ν* = 0) and without contributing to *λ*(*B*_*v*_); reversible resuscitation (*νB*_*nv*_ → *B*_*v*_, *ν >* 0) is analysed in Remark 2.

(A10) All baseline parameters are strictly positive constants, with 0 *< θ <* 1.

Figure 1 displays the baseline compartmental flow alongside the two optional feedback extensions (*ωR*→ *S* and *νB*_*nv*_ →*B*_*v*_).

**Figure 1.**
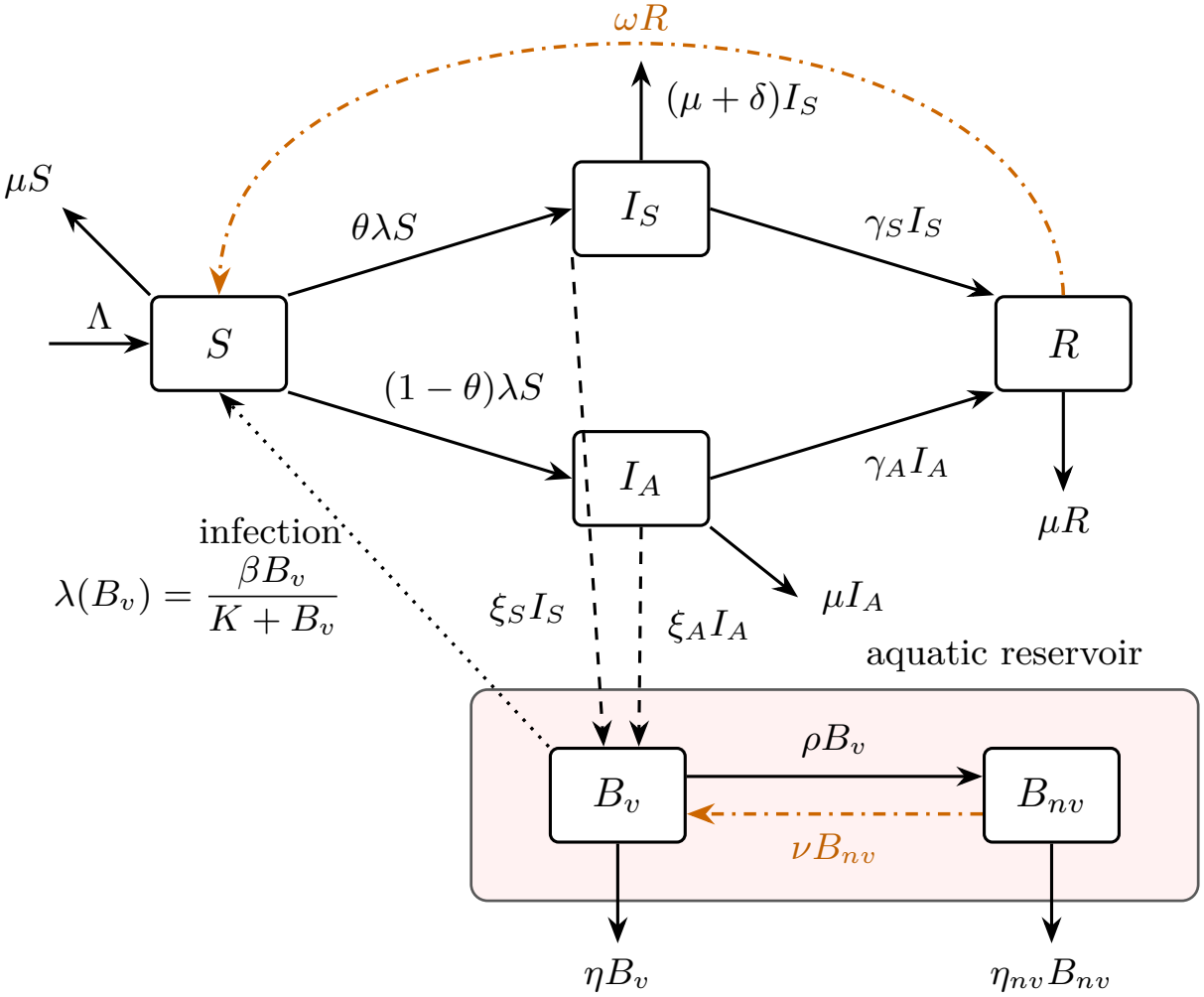
Flowchart of the baseline cholera model (1) (*ω* = *ν* = 0) and its feedback extensions. Solid arrows denote baseline human transfers, mortality, irreversible conversion *ρB*_*v*_, and bacterial clearance/decay (*ηB*_*v*_, *η*_*nv*_*B*_*nv*_); dashed arrows denote bacterial shedding into the infectious reservoir (*B*_*v*_); the dotted arrow denotes the force of infection *λ*(*B*_*v*_) = *βB*_*v*_*/*(*K* + *B*_*v*_); dash-dotted orange arrows denote the optional feedback extensions for waning immunity (*ωR* →*S*, Section 3.1) and bacterial resuscitation (*νB*_*nv*_ →*B*_*v*_, Remark 2). When *ω* = *ν* = 0, both *R* and *B*_*nv*_ act as downstream sinks.

Assumptions (A1)–(A10) yield the baseline six-dimensional ODE system

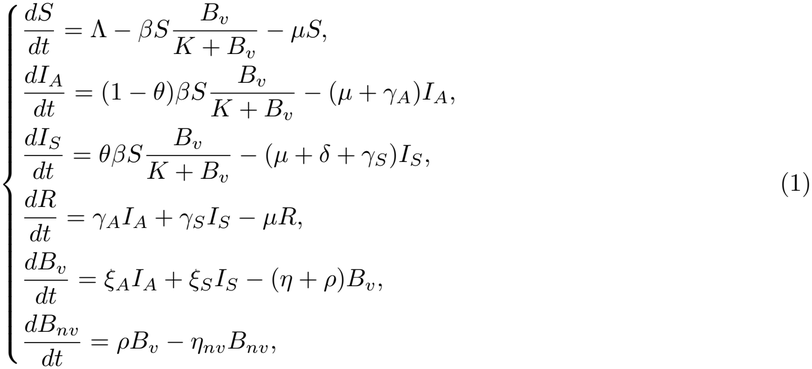

with 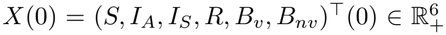. Variables *B*_*v*_, *B*_*nv*_, and *K* share concentration units *U*, and *ξ*_*A*_, *ξ*_*S*_ have units *U* person^*−*1^ day^*−*1^. Table 1 summarizes all parameters and units.

**Table 1:** Parameters and dimensional conventions of system (1) (illustrative values in Table 4).

| Parameter | Meaning | Units |
|---|---|---|
| Λ | Recruitment into the susceptible population | persons day<sup>−1</sup> |
| *μ* | Common natural mortality rate | day<sup>−1</sup> |
| *δ* | Additional cholera-induced mortality rate in *I<sub>S</sub>* | day<sup>−1</sup> |
| *β* | Maximum per-susceptible exposure hazard | day<sup>−1</sup> |
| *θ* | Fraction of incident infections that are symptomatic | dimensionless |
| *γ<sub>A</sub>*, *γ<sub>S</sub>* | Recovery rates of asymptomatic and symptomatic individuals | day<sup>−1</sup> |
| *ξ<sub>A</sub>*, *ξ<sub>S</sub>* | Effective shedding contributions to environmental concentration | *U* person<sup>−1</sup> day<sup>−1</sup> |
| *η*, *ρ*, *η<sub>nv</sub>* | Infectious clearance, conversion to *B<sub>nv</sub>*, and non-infectious decay | day<sup>−1</sup> |
| *K* | Half-saturation concentration | *U* |
| *ω*, *ν* | Optional feedback extensions: immunity waning (*ωR*→*S*) and resuscitation (*νB<sub>nv</sub>*→*B<sub>v</sub>*) | day<sup>−1</sup> |

### 2.2 Threshold quantities and summary of global dynamics

Set

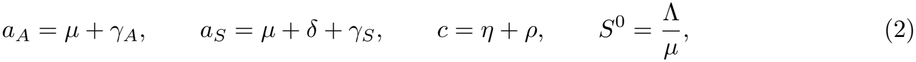

and define the expected cumulative bacterial shedding per incident infection *Q* and dimensionless pathway weights (*w*_*A*_, *w*_*S*_):

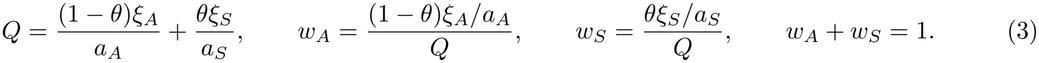

Linearizing (1) around its unique disease-free equilibrium *E*_0_ = (*S*^0^, 0, 0, 0, 0, 0) with new human infections in F and shedding plus removals in *V* [19] yields the human-generation basic reproduction number

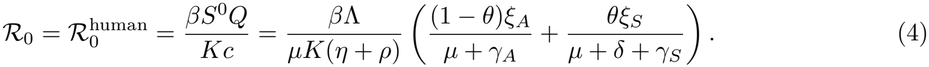

Placing bacterial shedding into the new-infection matrix instead gives the alternative split-generation convention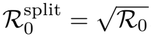, which shares the invasion threshold at unity [2, 14, 15] (Electronic Supplementary Material S1, Proposition S1).

Global threshold dynamics for differential-infectivity cholera models with nonlinear incidence are well established [20, 21, 22]. Electronic Supplementary Material S1 (Section S4, Theorems S1–S6) proves that system (1) is well-posed, positively invariant, and uniformly bounded in 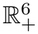; that *E*_0_ is globally attractive in 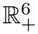 whenever ℛ_0_ ≤ 1 and globally asymptotically stable for ℛ_0_ *<* 1 [23]; and that whenever ℛ_0_ *>* 1, a unique positive endemic equilibrium *E*^*\**^ exists and is globally asymptotically stable in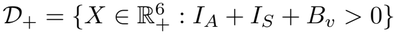 via a Volterra–AM–GM Lyapunov function. Supporting dynamical trajectories, equilibrium branches, matched-hierarchy simulations, and local elasticities of ℛ_0_ are provided in Electronic Supplementary Material S1 (Sections S1–S2).

## 3 Downstream neutrality, feedback extensions and excretion kernels

### 3.1 Downstream reduction and feedback extensions

#### Proposition 1

(Downstream reduction). *For fixed upstream initial values* (*S, I*_*A*_, *I*_*S*_, *R, B*_*v*_)(0) *and fixed parameters in those five equations, changing B*_*nv*_(0) *or η*_*nv*_, *or deleting the B*_*nv*_ *equation while keeping* −(*η* + *ρ*)*B*_*v*_, *leaves* (*S, I*_*A*_, *I*_*S*_, *R, B*_*v*_)(*t*) *unchanged*.

*Proof*. The first five equations of (1) are closed and independent of 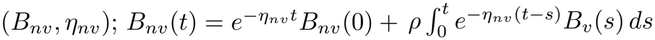. □

#### *Remark* 1

(Matched hierarchy H_1_–H_3_). Comparing H_1_: (*S, I*_*S*_, *R, B*_*v*_) (*θ* = 1, *I*_*A*_(0) = 0), H_2_:(*S, I*_*A*_, *I*_*S*_, *R, B*_*v*_), and H_3_: full system (1) under shared (Λ, *µ, β, K, γ*_*S*_, *δ, ξ*_*S*_) and *c* = *η* + *ρ* gives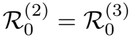and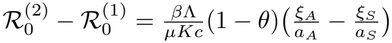. Thus symptom-class allocation shifts ℛ_0_ whenever *ξ*_*A*_*/a*_*A*_ ≠ *ξ*_*S*_*/a*_*S*_, whereas appending *B*_*nv*_ (H_2_ →H_3_) leaves ℛ_0_ and all upstream trajectories invariant (Supplementary Material S1, Figure S4).

In (1), both *R* and *B*_*nv*_ are mathematically downstream because neither feeds back into the four-state transmission core. Two biologically natural feedback extensions (dash-dotted orange arrows in Figure 1) delimit this neutrality.

Waning immunity (*ωR*→ *S*) and its 12-parameter reduced form.

Replacing (A6) with temporary immunity of mean duration 1*/ω* (*ω >* 0) gives

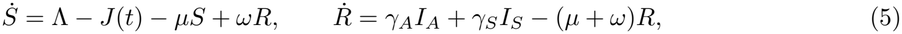

with *J*(*t*) = *β*(*t*)*SB*_*v*_*/*(*K* + *B*_*v*_). Solving the linear (*I*_*A*_, *I*_*S*_, *R*) cascade yields 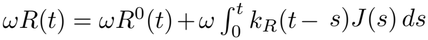, governed by the immunity-return kernel

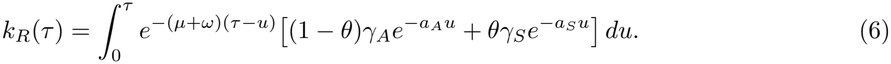

Thus *R* ceases to be downstream as soon as *ω >* 0, feeding back into *S* and altering structural identifiability (Section 4.3), whereas *B*_*nv*_ remains downstream for every *ω* ≥ 0. Scaling human states by *p* (i.e., *S*_*p*_ = *pS, I*_*A,p*_ = *pI*_*A*_, *I*_*S,p*_ = *pI*_*S*_, *R*_*p*_ = *pR*) and the reservoir by *b*_*v*_ = *B*_*v*_*/K* eliminates the reporting–population and concentration scales, leaving a closed five-state observable system parameterized (for known *µ* and initial infection seed) by the **12-parameter reduced vector**

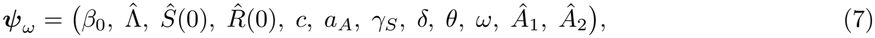

where 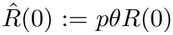, *Ŝ*(0) := *pθS*(0), *Â*_1_ := (1 − *θ*)*ξ*_*A*_*/*(*pθK*), and *Â*_2_ := *ξ*_*S*_*/*(*pK*). While the structural identifiability audit in Table 3 analyses the autonomous case (*β*(*t*) ≡ *β*_0_), our practical identifiability diagnostics in Section 5.2 also examine multi-wave epidemics generated by seasonal exposure forcing

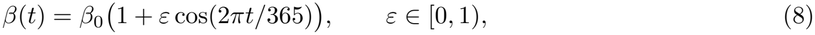

with *ε* = 0 (autonomous) contrasted against *ε* = 0.45 (annual multi-wave forcing) over 5- and 10-year horizons (*ωT >* 1).

#### *Remark* 2

(Bacterial resuscitation *νB*_*nv*_ →*B*_*v*_ and residual hyperinfectivity attenuation). Symmetrically, allowing dormant or VBNC bacteria in *B*_*nv*_ to resuscitate into *B*_*v*_ at rate *ν >* 0 [6, 7] modifies the environmental block to

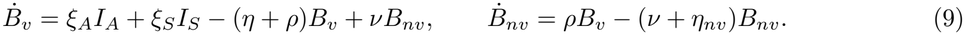

Here *B*_*nv*_ ceases to be dynamically neutral. Inverting the 2 ×2 environmental transfer matrix yields the expected infectious residence time of a shed bacterium,

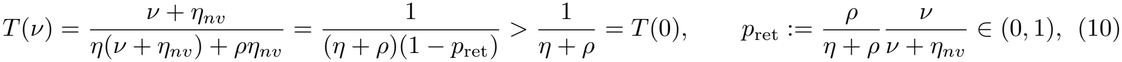

so resuscitation increases ℛ_0_(*ν*) = (*βS*^0^*Q/K*) *T* (*ν*) *>ℛ*_0_(0) and replaces (*s* + *c*)^*−*1^ in the environmental Laplace filter with (*s* + *ν* + *η*_*nv*_)*/*[(*s* + *c*)(*s* + *ν* + *η*_*nv*_) − *ρν*]. Breaking dynamical neutrality does *not*, however, resolve bacterial non-identifiability: because only *c* = *η* + *ρ, d*_*nv*_ = *ν* + *η*_*nv*_, and *ρν* enter *B*_*v*_, the continuous transformation

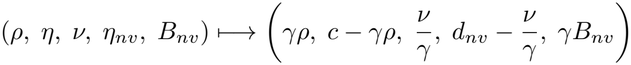

(for any *γ >* 0 preserving positivity) leaves (*S, I*_*A*_, *I*_*S*_, *R, B*_*v*_)(*t*) and *T* (*ν*) invariant (verified numerically to 1.1 ×10^*−*12^). An analogous conclusion holds in hyperinfectivity-attenuation models [4, 5, 20] where *ν* = 0 but *B*_*nv*_ retains lower positive infectivity *λ* = *β*_*v*_*B*_*v*_*/*(*K*_*v*_ + *B*_*v*_) + *β*_*nv*_*B*_*nv*_*/*(*K*_*nv*_ + *B*_*nv*_) (*K*_*nv*_≫ *K*_*v*_): *B*_*nv*_ again ceases to be downstream, ℛ_0_ increases by the factor 1 + (*ρ/η*_*nv*_)(*β*_*nv*_*K*_*v*_)*/*(*β*_*v*_*K*_*nv*_), and the linearized environmental filter acquires the identical one-zero, two-pole rational structure 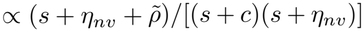, adding a fourth exponential pole that further degrades practical identifiability under *O*_1_ without resolving (1 − *θ*) or concentration scale.

### 3.2 Excretion kernel, growth-rate relation, and equivalence to biphasic shedding

Age-of-infection kernel models of cholera are developed in [24], and the Laplace-transform link between exponential growth rate *r* and ℛ_0_ follows [13]. Here we use the explicit two-exponential kernel of (1) to expose structural indistinguishability, including equivalence to an all-symptomatic biphasic-shedding model, and to quantify generation-interval misspecification bias.

Solving (*I*_*A*_, *I*_*S*_, *B*_*v*_) in cascade yields

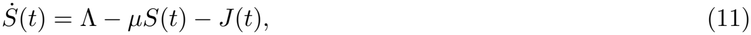

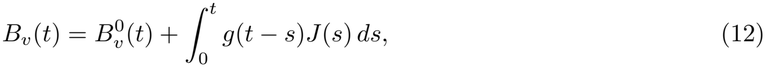

where 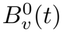 collects the transient from (*I*_*A*_(0), *I*_*S*_(0), *B*_*v*_(0)),

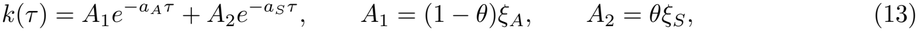

is the *human excretion kernel* 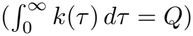, and

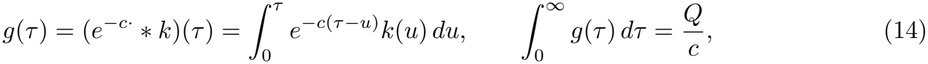

is the *human-to-reservoir convolution kernel*. Taking the Laplace transform 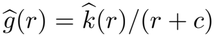of the linearized relation *J*(*t*) ≈ (*βS*^0^*/K*)*B*_*v*_(*t*) yields the Lotka–Euler equation for the initial growth rate *r*:

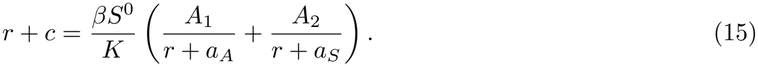

Eliminating *βS*^0^*/K* via ℛ_0_ = (*βS*^0^*/K*)(*Q/c*) expresses 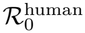 purely in terms of *r* and the kernel parameters (*c, a*_*A*_, *a*_*S*_, *w*_*A*_, *w*_*S*_) [13]:

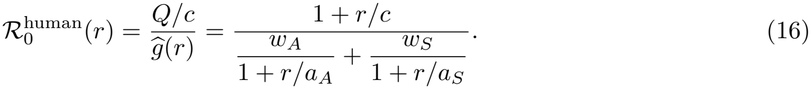

In a partially susceptible population with initial fraction *S*(0)*/S*^0^, the identical relation links the observed initial epidemic growth rate *r*_eff_ to the initial effective reproduction number ℛ_eff_(0) = ℛ_0_*S*(0)*/S*^0^:

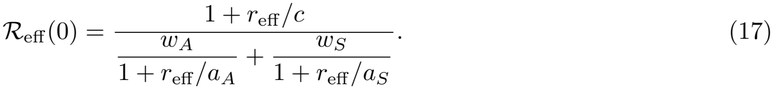

Equations (16)–(17) show that misspecifying the generation-interval distribution [13], either by replacing the serial convolution *g* with a single exponential 1 + *rT*_*g*_ of matched mean generation interval *T*_*g*_ = 1*/c* + *w*_*A*_*/a*_*A*_ + *w*_*S*_*/a*_*S*_, or by omitting the asymptomatic class (*θ* = 1, (1 + *r/c*)(1 + *r/a*_*S*_)), introduces systematic bias, while conflating 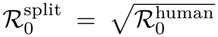 with 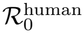 creates a large scale discrepancy (quantified in Section 5.1).

In linear compartmental realization theory, distinct internal structures sharing the same input–output transfer function are indistinguishable from external input–output trajectories [16, 17]. Applied to (11)– (13), this result holds across *both* biological ordering regimes, whether untreated asymptomatic carriage resolves faster than severe clinical illness (*a*_*A*_ *> a*_*S*_) or antibiotic therapy and clinical isolation shorten effective symptomatic shedding below asymptomatic carriage (*a*_*S*_ *> a*_*A*_).

#### Proposition 2

(Observational equivalence to all-symptomatic biphasic shedding). *For any a*_*A*_ ≠*a*_*S*_, *set a*_fast_ = max(*a*_*A*_, *a*_*S*_) *and a*_slow_ = min(*a*_*A*_, *a*_*S*_), *with corresponding shedding weights* (*A*_fast_, *A*_slow_) = (*A*_1_, *A*_2_) *if a*_*A*_ *> a*_*S*_ *or* (*A*_2_, *A*_1_) *if a*_*S*_ *> a*_*A*_. *Consider an all-symptomatic (θ*_bi_ = 1*) two-stage biphasic-shedding model in which every newly infected host enters an acute stage I*_1_ *(exit rate a*_fast_, *shedding ξ*_1_*) and progresses at rate σ* ∈ (0, *a*_fast_ − *µ*] *to a convalescent stage I*_2_ *(exit rate a*_slow_, *shedding ξ*_2_):

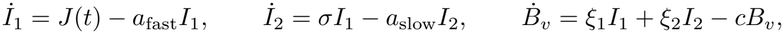

*with reported incidence y*_bi_(*t*) = *p*_bi_*J*(*t*). *Setting*

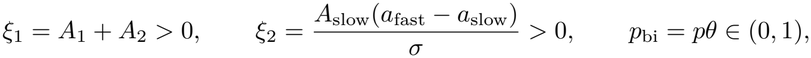

*yields the identical excretion kernel k*_bi_(*τ*) ≡ *k*(*τ*) *(and transfer function*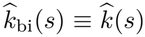 [16, 17]) for all *τ*≥ 0 *(whereas in the degenerate case a*_*A*_ = *a*_*S*_ = *a, k*(*τ*) = (*A*_1_ + *A*_2_)*e*^*−aτ*^ *collapses directly to a single-stage all-symptomatic model with ξ*_1_ = *A*_1_ + *A*_2_*). For matched initial states (e*.*g*., *purely environmental seeding I*_*A*_(0) = *I*_*S*_(0) = *I*_1_(0) = *I*_2_(0) = 0*), both models generate identical trajectories of S*(*t*), *B*_*v*_(*t*), *B*_*nv*_(*t*), *and reported clinical incidence y*_1_(*t*) = *p j*_*S*_(*t*).

*Proof*. Solving the linear cascade for a unit impulse at *τ* = 0 gives 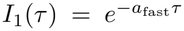and 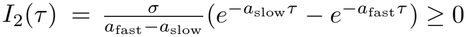,*so*

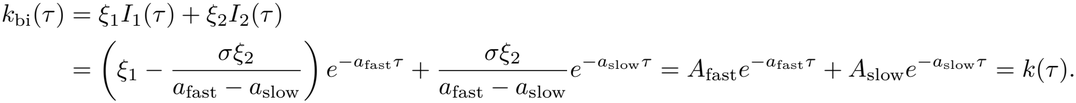

Since *p*_bi_*J*(*t*) = *pθJ*(*t*) = *p j*_*S*_(*t*), (11)–(12) and all clinical and environmental outputs coincide.

However, **observing the recovered compartment** *R*(*t*) **(or longitudinal seroprevalence** *R*(*t*)*/N* (*t*)**) breaks this equivalence**: in the parallel model, cumulative entries into *R* occur from both *I*_*A*_ and *I*_*S*_ at rates *γ*_*A*_ and *γ*_*S*_ (with mortality *δ* acting only on fraction *θ*), whereas in the serial biphasic model recovery occurs through (*a*_fast_ − *µ* − *σ*)*I*_1_ + (*a*_slow_ − *µ* − *δ*_bi_)*I*_2_. Serological measurements therefore probe internal recovery structure beyond the shedding transfer function 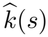.

#### *Remark* 3

(Inclusion of direct short-cycle human-to-human transmission). Adding a direct household or short-cycle transmission pathway *λ*_dir_ = *β*_*A*_*I*_*A*_ + *β*_*S*_*I*_*S*_ alongside *λ*(*B*_*v*_) [2, 11, 25] replaces *J*(*t*) by *S*(*t*)[*β*_*A*_*I*_*A*_ + *β*_*S*_*I*_*S*_ + *βB*_*v*_*/*(*K* + *B*_*v*_)]. In the low-contamination or early-epidemic regime (*B*_*v*_ ≪ *K*), the total renewal kernel is the sum of an instantaneous human kernel 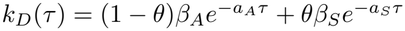 and the reservoir convolution (*β/K*)*g*(*τ*), raising the observable transfer function numerator from degree 1 to degree 2:

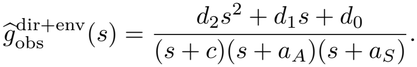

Because *k*_*D*_(*τ*) shares the same two human poles {*a*_*A*_, *a*_*S*_*}*, Proposition 2 extends directly to the combined kernel in the linear regime (modifying *β*_bi,1_, *β*_bi,2_ analogously to *ξ*_1_, *ξ*_2_). Nonlinear reservoir saturation *B*_*v*_*/*(*K* + *B*_*v*_) distinguishes direct from waterborne pathways only near high-contamination saturation [11], while introducing two extra human rates (*β*_*A*_, *β*_*S*_) that further degrade practical identifiability of *w*_*A*_ from single-wave case counts.

## 4 Structural identifiability under realistic observation maps

### 4.1 Observation-map hierarchy with seroprevalence proportions

Let *j*_*S*_(*t*) = *θβSB*_*v*_*/*(*K* + *B*_*v*_) denote symptomatic incidence. Clinical surveillance captures an unknown fraction *p* ∈ (0, 1] of symptomatic cases; environmental assays (qPCR, plate counts) measure bacterial concentrations up to unknown proportionality gains *κ*_*v*_, *κ*_*nv*_ *>* 0 unless externally calibrated; and serological surveys measure the *seroprevalence proportion R*(*t*)*/N* (*t*) rather than the absolute headcount *R*(*t*). We define seven nested observation maps:

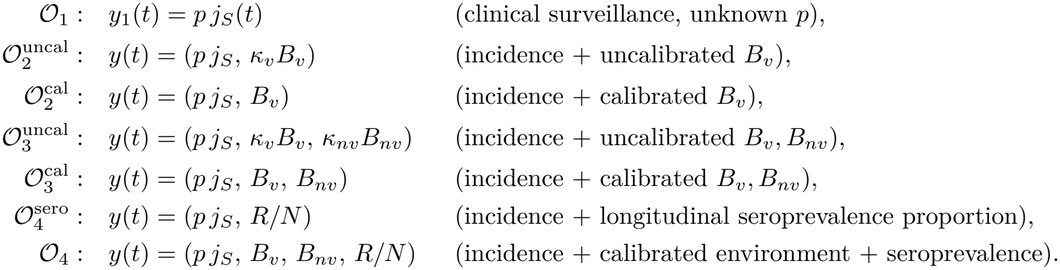

We also evaluate *demographic anchors* (knowing the reporting fraction *p*, the initial population *N* (0) or *S*(0), or recruitment Λ) to determine which anchors resolve population-scale ambiguity and identify *θ*.

### 4.2 Continuous symmetries, discrete pole permutations, and observable reduction

#### Proposition 3

(Removal–conversion indistinguishability). *For any h* ∈ (−*η, ρ*), *replacing* (*η, ρ*) ↦ (*η* + *h, ρ* − *h*) *leaves* (*S, I*_*A*_, *I*_*S*_, *R, B*_*v*_)(*t*) *unchanged. Thus η and ρ are structurally non-identifiable under* 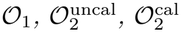 *and* 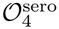.

*Proof*. The sum *c* = *η* + *ρ >* 0 and the upstream five-state subsystem are preserved (Figure 2). □

**Figure 2.**
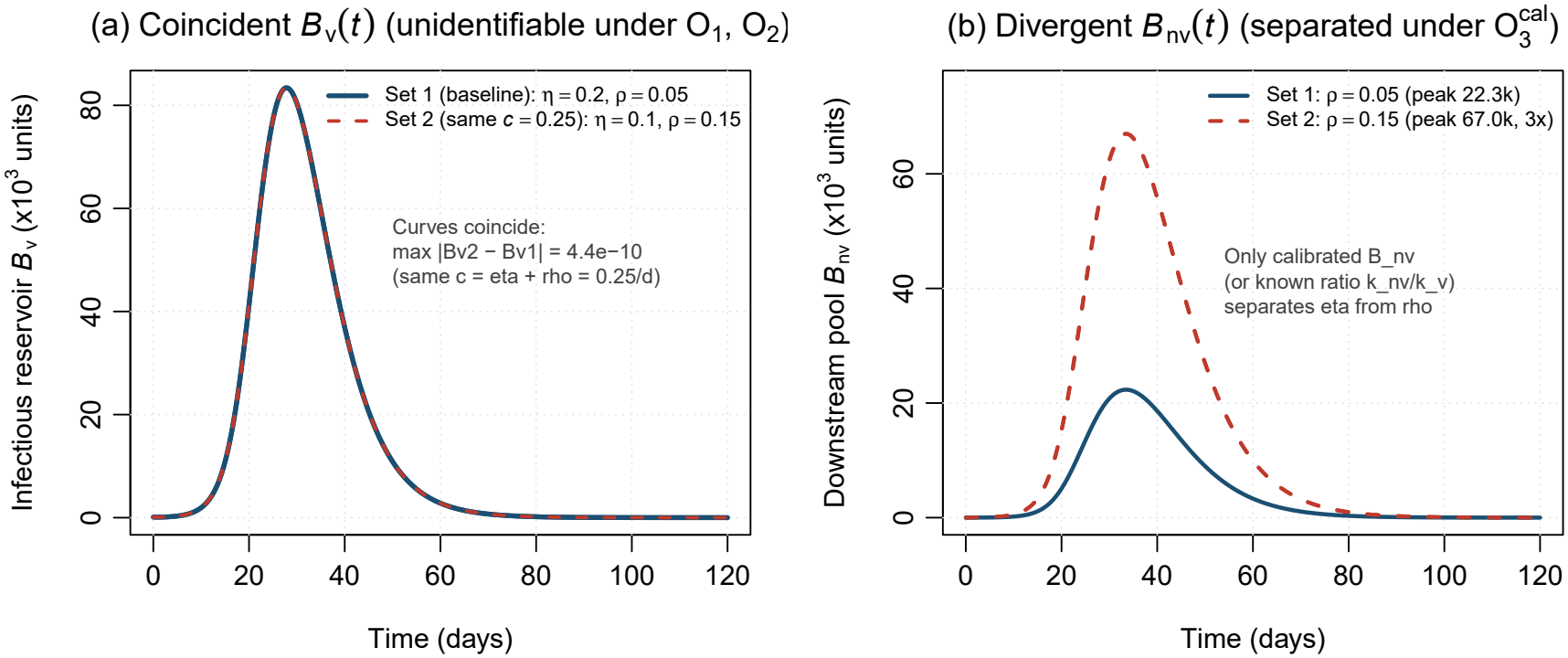
Indistinguishability of environmental clearance (*η*) and conversion (*ρ*) under Proposition 3 at the Table 4 baseline (*c* = *η* + *ρ* = 0.25 day^*−*1^; Set 1: *η* = 0.20, *ρ* = 0.05; Set 2: *η* = 0.10, *ρ* = 0.15). (a) Infectious reservoir trajectories *B*_*v*_(*t*) coincide to numerical tolerance 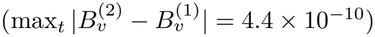, rendering (*η, ρ*) unidentifiable under *O*_1_ and *O*_2_. (b) Downstream pool *B*_*nv*_(*t*) diverges by a factor of three (*ρ*_2_*/ρ*_1_ = 3), illustrating the signal visible only under calibrated 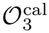.

#### Proposition 4

(Scale invariance and uncalibrated environmental assays). *For any κ >* 0, *replacing* (*B*_*v*_, *B*_*nv*_, *K, ξ*_*A*_, *ξ*_*S*_) ↦ (*κB*_*v*_, *κB*_*nv*_, *κK, κξ*_*A*_, *κξ*_*S*_) *(including environmental initial states) leaves* (*S, I*_*A*_, *I*_*S*_, *R*), *p j*_*S*_, *R/N, and* ℛ_0_ *invariant. Under* 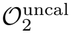, *setting κ*_*v*_ ↦ *κ*_*v*_*/κ also preserves κ*_*v*_*B*_*v*_, *so uncalibrated environmental measurements do not break scale invariance. Under*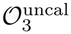, *only η*_*nv*_ *and ρκ*_*nv*_*/κ*_*v*_ *become identifiable; separating η from ρ requires knowing the relative calibration κ*_*nv*_*/κ*_*v*_.

*Proof. B*_*v*_*/*(*K*+*B*_*v*_) is invariant, environmental equations scale by *κ*, and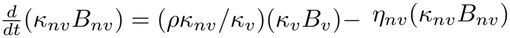. □

#### Proposition 5

(Observable reduction, non-identifiability of 1 −*θ*, and reporting invariance). *In the rescaled coordinates*

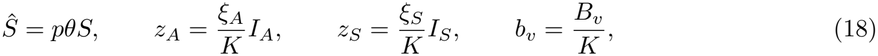

*system* (1) *reduces to the closed four-state observable system*

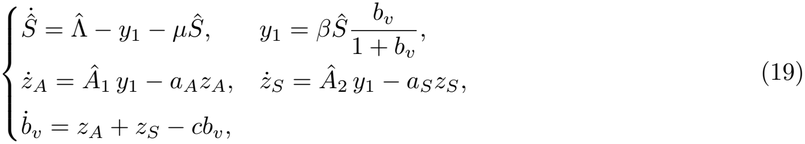

*governed solely by the eight reduced parameter combinations*

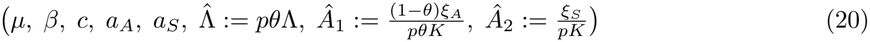

*and four initial states* (*Ŝ*(0), *z*_*A*_(0), *z*_*S*_(0), *b*_*v*_(0)). *Consequently:*

1. Three continuous human symmetries *leave* (*y*_1_, *B*_*v*_, *B*_*nv*_) *invariant: (i) symptomatic removal split* (*γ*_*S*_, *δ*) ↦ (*γ*_*S*_ + *d, δ* − *d*); *(ii) demographic–symptom scaling* 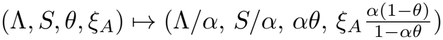 *(rescaling I*_*A*_(0) *to preserve z*_*A*_(0)*), proving that* ***the asymptomatic fraction*** 1 − *θ* ***is not structurally identifiable from clinical incidence***; *and (iii) reporting–population scaling* (*p*, Λ, *S, I*_*A*_, *I*_*S*_, *R, ξ*_*A*_, *ξ*_*S*_) ↦ (*α*_*p*_*p*, Λ*/α*_*p*_, *S/α*_*p*_, *I*_*A*_*/α*_*p*_, *I*_*S*_*/α*_*p*_, *R/α*_*p*_, *α*_*p*_*ξ*_*A*_, *α*_*p*_*ξ*_*S*_), *which also leaves R/N invariant when population scale N is unknown*.
2. Reporting-invariance of ℛ_0_, ℛ_eff_(0), and *w*_*A*_: *In terms of* (20),

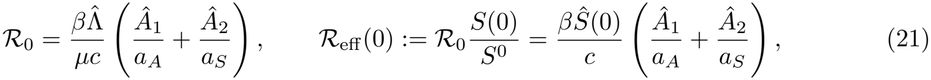

*and w*_*A*_ = (*Â*_1_*/a*_*A*_)*/*(*Â*_1_*/a*_*A*_ + *Â*_2_*/a*_*S*_). *Thus p cancels algebraically in* ℛ_0_, ℛ_eff_(0), *and w*_*A*_.

*Proof*. Multiplying the equations for (*S, I*_*A*_, *I*_*S*_, *B*_*v*_) by (*pθ, ξ*_*A*_*/K, ξ*_*S*_*/K*, 1*/K*) yields (19). Direct substitution verifies symmetries (i)–(iii) and 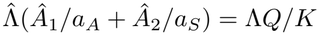, yielding (21). □

Local versus global identifiability and exact four-to-one discrete pole multiplicity.

Continuous symmetries characterize *local* identifiability; *global* identifiability requires determining all discrete symmetries of the input–output map [16, 17]. In (19), the linear subsystem (*z*_*A*_, *z*_*S*_, *b*_*v*_) driven by *y*_1_(*t*) has rational transfer function

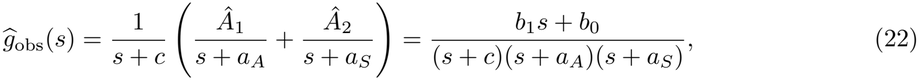

with *b*_1_ = *Â*_1_ + *Â*_2_ *>* 0 and *b*_0_ = *Â*_1_*a*_*S*_ + *Â*_2_*a*_*A*_ *>* 0.

#### Proposition 6

(Exact four-to-one discrete fibre under *O*_1_ and global invariance of ℛ_0_, ℛ_eff_(0)). *Assume a*_*A*_ ≠ *a*_*S*_, *set a*_min_ = min(*a*_*A*_, *a*_*S*_), *a*_max_ = max(*a*_*A*_, *a*_*S*_), *and z*_0_ = *b*_0_*/b*_1_ ∈ (*a*_min_, *a*_max_), *and assume the generic condition c* ∉ {*a*_*A*_, *a*_*S*_, *z*_0_}. *Then:*

1. *Exactly* ***four*** *ordered positive tuples*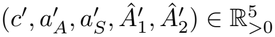 *realize the identical transfer function ĝ*_obs_(*s*): *the baseline environmental assignment c*^*′*^ = *c with* {*a*^*′*^_*A*_, *a*^*′*^_*S*_} = {*a*_min_, *a*_max_} *(two class-label orderings, swapping w*_*A*_ ↔ *w*_*S*_*), together with a unique human–environment pole swap:*

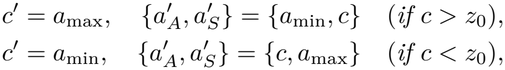

*with positive residues* 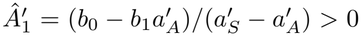*and* 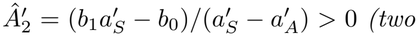 *orderings). (At the boundary c* ∈ {*a*_*A*_, *a*_*S*_ *}the fibre has size* 2, *whereas c* = *z*_0_ *induces pole–zero cancellation*.)
2. *For primary index-case seeding*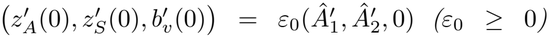 *and shared* (*µ, β*, 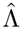, *Ŝ*(0)), *all four tuples generate* ***identical nonlinear solutions*** (*Ŝ*(*t*), *b*_*v*_(*t*), *y*_1_(*t*)) *of* (19) *with nonnegative states for all t* ≥ 0.
3. *Both* 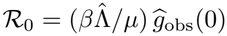*and ℛ* _eff_(0) = *βŜ*(0) *ĝ*_obs_(0) *depend solely on ĝ*_obs_(0) = *b*_0_*/*(*ca*_*A*_*a*_*S*_) *and are therefore* ***globally invariant across all four tuples***, *whereas w*_*A*_ *is only* ***locally identifiable***.

*Proof*. Since *c, a*_min_, *a*_max_ are distinct and *c* ≠ *z*_0_, the poles {*c*^*′*^, *a*^*′*^_*A*_, *a*^*′*^_*S*_} must equal {*c, a*_min_, *a*_max_} as a set. For any choice of *c*^*′*^ leaving human poles *p*_1_ *< p*_2_, partial fractions give *R*_1_ = *b*_1_(*z*_0_ −*p*_1_)*/*(*p*_2_ −*p*_1_) and *R*_2_ = *b*_1_(*p*_2_− *z*_0_)*/*(*p*_2_− *p*_1_), so (*R*_1_, *R*_2_) *>* (0, 0) holds if and only if *p*_1_ *< z*_0_ *< p*_2_. Because *a*_min_ *< z*_0_ *< a*_max_, *c*^*′*^ = *c* always straddles *z*_0_. If *c > z*_0_, then *a*_min_ *< z*_0_ *< c* straddles *z*_0_ (*c*^*′*^ = *a*_max_) whereas min(*c, a*_max_) *> z*_0_ fails (*c*^*′*^ = *a*_min_); symmetrically, if *c < z*_0_, *c < z*_0_ *< a*_max_ straddles *z*_0_ (*c*^*′*^ = *a*_min_) whereas max(*c, a*_min_) *< z*_0_ fails (*c*^*′*^ = *a*_max_). Each valid pair {*p*_1_, *p*_2_} admits two labellings (*a*^*′*^_*A*_, *a*^*′*^_*S*_), giving four positive tuples. Under index-case seeding 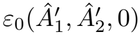 the homogeneous reservoir transient equals *ε*_0_*g*_obs_(*t*), which coincides across all four tuples; Cauchy–Lipschitz uniqueness for 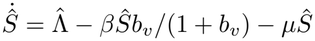 then forces identical nonlinear trajectories (*Ŝ*(*t*), *b*_*v*_(*t*), *y*_1_(*t*)) for all *t* ≥ 0. □

At Table 4 (*c* = 0.25 *> z*_0_ = 0.174), the four tuples yield *w*_*A*_ ∈ {0.425, 0.575, 0.633, 0.367}; in a persistent-reservoir regime (*c* = 0.05 *< z*_0_ = 0.174), they span *w*_*A*_ ∈ {0.425, 0.575, 0.950, 0.050} while keeping ℛ _0_ identical.

### 4.3 Algorithmic local identifiability audit: seroprevalence proportion and demographic anchors

To verify local identifiability across all observation maps and demographic anchors for both *ω* = 0 and *ω >* 0 (autonomous case *ε* = 0), we implemented a Python prime-field Lie-derivative observability– identifiability Jacobian rank audit (`structural_identifiability_audit.py`) following Sedoglavic [26] (see also [27, 28]), evaluated up to Taylor order 16 modulo *P* = 2^61^ −1 at generic rational parameter points. Validated first on the SIWR cholera benchmark of Eisenberg et al. [11] (*N* = 1, *y* = *k*_rep_*I*), the script recovers exact Jacobian rank 9*/*10, individual local identifiability of (*µ, β*_*I*_, *γ, ξ, k*_rep_, *S*(0), *I*(0)), and the known one-dimensional environmental scaling nullspace on 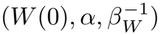.

A Jacobian rank test determines the exact *dimension* of the locally identifiable manifold and (via zero coordinates in the nullspace) which individual parameters and initial conditions are locally identifiable; it does not by itself yield an algebraic generating basis or detect discrete symmetries. The explicit identifiable combinations in Table 2 and the discrete pole permutations above are therefore established analytically via (19) and (22), with their local dimension corroborated by the rank audit.

**Table 2:**
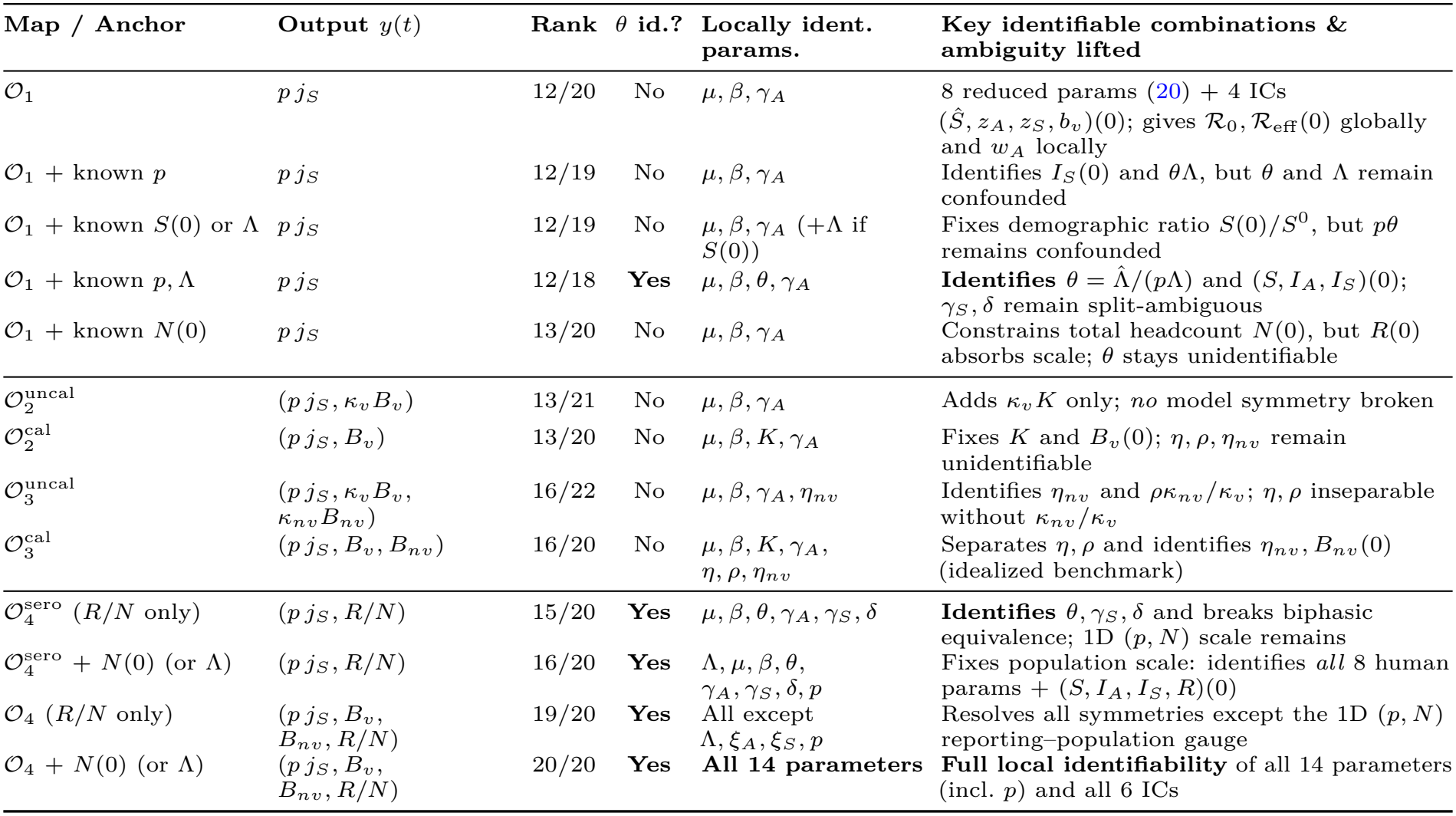
Local structural identifiability decision map for the autonomous permanent-immunity model (1) (*ω* = 0) with unknown reporting *p*∈ (0, 1], unknown initial states, assay gains *κ*_*v*_, *κ*_*nv*_ *>* 0, and seroprevalence proportion *R/N*. Ranks are prime-field Lie-derivative Jacobian ranks (identified / active unknowns). Demographic anchor rows specify what is required to identify *θ*.

**Table 3:**
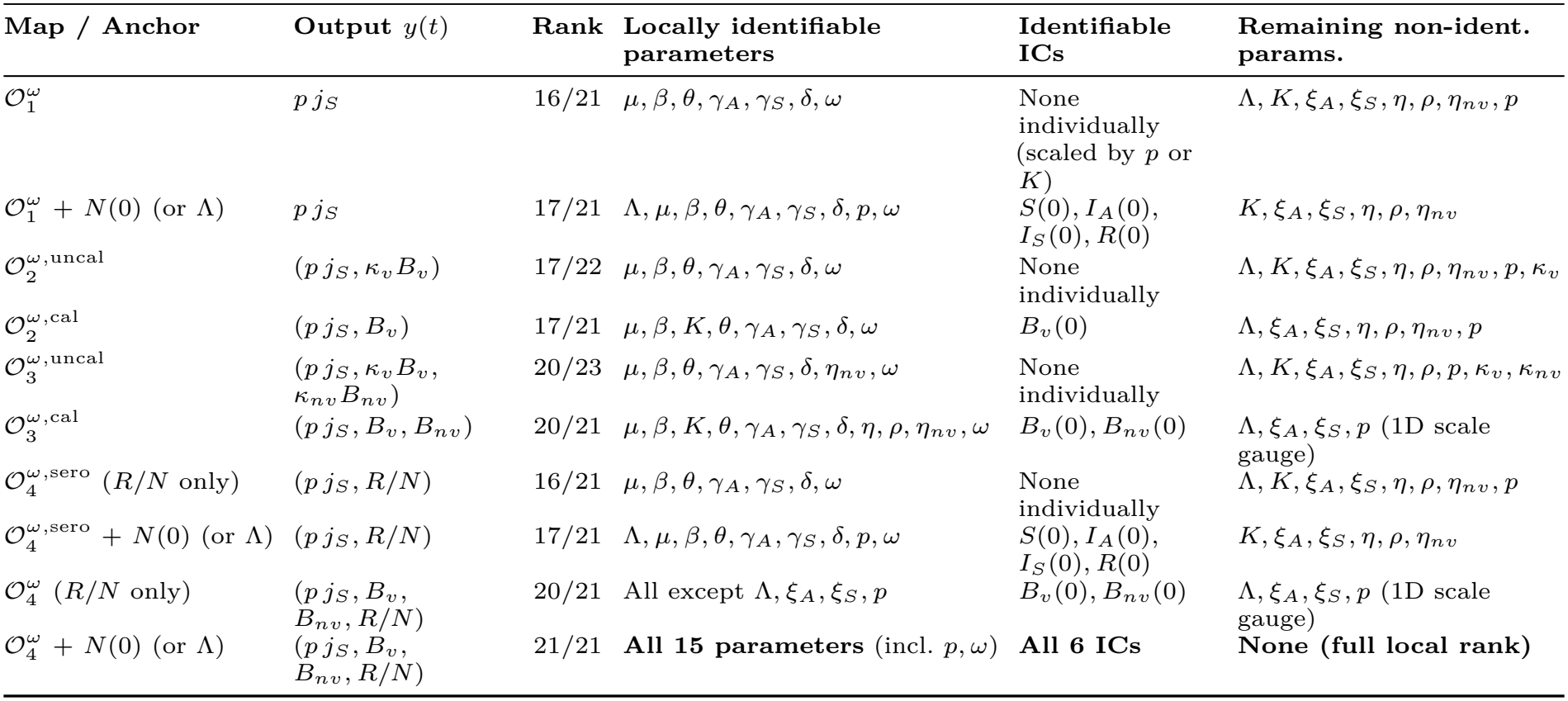
Local structural identifiability decision map for the *autonomous* waning-immunity extension (5) (*ω >* 0, *ε* = 0; 14 model parameters + *p* + 6 initial states = 21 base unknowns, plus assay gains where uncalibrated). Feedback through *ωR* →*S* identifies (*θ, γ*_*S*_, *δ, ω*) structurally from *p j*_*S*_ alone, while a single demographic anchor (*N* (0), Λ, or *p*) fixes the human scale; environmental symmetries persist unchanged.

| **Map / Anchor** | **Output** *y*(*t*) | **Rank** | **Locally identifiable parameters** | **Identifiable ICs** | **Remaining non-ident. params.** |
|---|---|---|---|---|---|
| 𝒪<sub>1</sub><sup>*ω*</sup> | *p* *j*<sub>*S*</sub> | 16/21 | *μ*, *β*, *θ*, *γ*<sub>*A*</sub>, *γ*<sub>*S*</sub>, *δ*, *ω* | None individually (scaled by *p* or *K*) | Λ, *K*, *ξ*<sub>*A*</sub>, *ξ*<sub>*S*</sub>, *η*, *ρ*, *η*<sub>*nv*</sub>, *p* |
| 𝒪<sub>1</sub><sup>*ω*</sup> + *N*(0) (or Λ) | *p* *j*<sub>*S*</sub> | 17/21 | Λ, *μ*, *β*, *θ*, *γ*<sub>*A*</sub>, *γ*<sub>*S*</sub>, *δ*, *p*, *ω* | *S*(0), *I*<sub>*A*</sub>(0), *I*<sub>*S*</sub>(0), *R*(0) | *K*, *ξ*<sub>*A*</sub>, *ξ*<sub>*S*</sub>, *η*, *ρ*, *η*<sub>*nv*</sub> |
| 𝒪<sub>2</sub><sup>*ω*,uncal</sup> | (*p* *j*<sub>*S*</sub>, *κ*<sub>*v*</sub>*B*<sub>*v*</sub>) | 17/22 | *μ*, *β*, *θ*, *γ*<sub>*A*</sub>, *γ*<sub>*S*</sub>, *δ*, *ω* | None individually | Λ, *K*, *ξ*<sub>*A*</sub>, *ξ*<sub>*S*</sub>, *η*, *ρ*, *η*<sub>*nv*</sub>, *p*, *κ*<sub>*v*</sub> |
| 𝒪<sub>2</sub><sup>*ω*,cal</sup> | (*p* *j*<sub>*S*</sub>, *B*<sub>*v*</sub>) | 17/21 | *μ*, *β*, *K*, *θ*, *γ*<sub>*A*</sub>, *γ*<sub>*S*</sub>, *δ*, *ω* | *B*<sub>*v*</sub>(0) | Λ, *ξ*<sub>*A*</sub>, *ξ*<sub>*S*</sub>, *η*, *ρ*, *η*<sub>*nv*</sub>, *p* |
| 𝒪<sub>3</sub><sup>*ω*,uncal</sup> | (*p* *j*<sub>*S*</sub>, *κ*<sub>*v*</sub>*B*<sub>*v*</sub>, *κ*<sub>*nv*</sub>*B*<sub>*nv*</sub>) | 20/23 | *μ*, *β*, *θ*, *γ*<sub>*A*</sub>, *γ*<sub>*S*</sub>, *δ*, *η*<sub>*nv*</sub>, *ω* | None individually | Λ, *K*, *ξ*<sub>*A*</sub>, *ξ*<sub>*S*</sub>, *η*, *ρ*, *p*, *κ*<sub>*v*</sub>, *κ*<sub>*nv*</sub> |
| 𝒪<sub>3</sub><sup>*ω*,cal</sup> | (*p* *j*<sub>*S*</sub>, *B*<sub>*v*</sub>, *B*<sub>*nv*</sub>) | 20/21 | *μ*, *β*, *K*, *θ*, *γ*<sub>*A*</sub>, *γ*<sub>*S*</sub>, *δ*, *η*, *ρ*, *η*<sub>*nv*</sub>, *ω* | *B*<sub>*v*</sub>(0), *B*<sub>*nv*</sub>(0) | Λ, *ξ*<sub>*A*</sub>, *ξ*<sub>*S*</sub>, *p* (1D scale gauge) |
| 𝒪<sub>4</sub><sup>*ω*,sero</sup> (*R*/*N* only) | (*p* *j*<sub>*S*</sub>, *R*/*N*) | 16/21 | *μ*, *β*, *θ*, *γ*<sub>*A*</sub>, *γ*<sub>*S*</sub>, *δ*, *ω* | None individually | Λ, *K*, *ξ*<sub>*A*</sub>, *ξ*<sub>*S*</sub>, *η*, *ρ*, *η*<sub>*nv*</sub>, *p* |
| 𝒪<sub>4</sub><sup>*ω*,sero</sup> + *N*(0) (or Λ) | (*p* *j*<sub>*S*</sub>, *R*/*N*) | 17/21 | Λ, *μ*, *β*, *θ*, *γ*<sub>*A*</sub>, *γ*<sub>*S*</sub>, *δ*, *p*, *ω* | *S*(0), *I*<sub>*A*</sub>(0), *I*<sub>*S*</sub>(0), *R*(0) | *K*, *ξ*<sub>*A*</sub>, *ξ*<sub>*S*</sub>, *η*, *ρ*, *η*<sub>*nv*</sub> |
| 𝒪<sub>4</sub><sup>*ω*</sup> (*R*/*N* only) | (*p* *j*<sub>*S*</sub>, *B*<sub>*v*</sub>, *B*<sub>*nv*</sub>, *R*/*N*) | 20/21 | All except Λ, *ξ*<sub>*A*</sub>, *ξ*<sub>*S*</sub>, *p* | *B*<sub>*v*</sub>(0), *B*<sub>*nv*</sub>(0) | Λ, *ξ*<sub>*A*</sub>, *ξ*<sub>*S*</sub>, *p* (1D scale gauge) |
| 𝒪<sub>4</sub><sup>*ω*</sup> + *N*(0) (or Λ) | (*p* *j*<sub>*S*</sub>, *B*<sub>*v*</sub>, *B*<sub>*nv*</sub>, *R*/*N*) | 21/21 | **All 15 parameters** (incl. *p*, *ω*) | **All 6 ICs** | **None (full local rank)** |

**Table 4:**
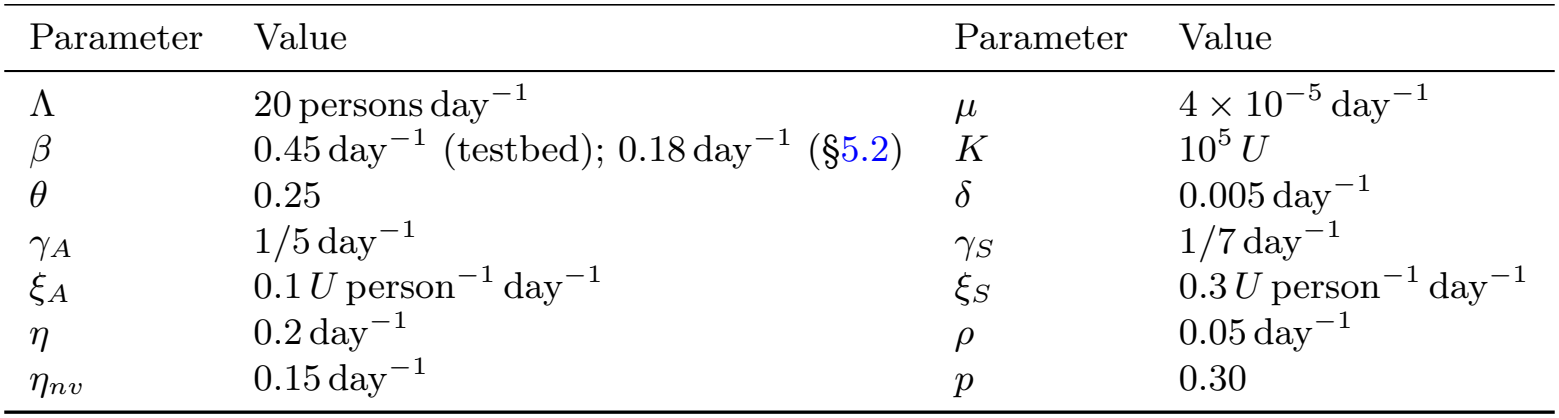
Baseline biological parameters used for the growth-rate bias analysis (Section 5.1), dynamical illustrations (Supplementary Material S1), and biological exit rates in Sections 5.2–6.

| Parameter | Value | Parameter | Value |
|---|---|---|---|
| Λ | 20 persons day<sup>−1</sup> | *µ* | 4 × 10<sup>−5</sup> day<sup>−1</sup> |
| *β* | 0.45 day<sup>−1</sup> (testbed); 0.18 day<sup>−1</sup> (§5.2) | *K* | 10<sup>5</sup> *U* |
| *θ* | 0.25 | *δ* | 0.005 day<sup>−1</sup> |
| *γ<sub>A</sub>* | 1/5 day<sup>−1</sup> | *γ<sub>S</sub>* | 1/7 day<sup>−1</sup> |
| *ξ<sub>A</sub>* | 0.1 *U* person<sup>−1</sup> day<sup>−1</sup> | *ξ<sub>S</sub>* | 0.3 *U* person<sup>−1</sup> day<sup>−1</sup> |
| *η* | 0.2 day<sup>−1</sup> | *ρ* | 0.05 day<sup>−1</sup> |
| *η<sub>nv</sub>* | 0.15 day<sup>−1</sup> | *p* | 0.30 |

Tables 2 (*ω* = 0) and 3 (*ω >* 0, autonomous) summarize the resulting decision maps, incorporating seroprevalence proportions *R/N* and demographic anchors (*p, N* (0), *S*(0), Λ).

Two lessons stand out from Tables 2 and 3. First, under permanent immunity (*ω* = 0), knowing *p* alone *or* knowing census scale (*S*(0), Λ, or *N* (0)) alone does not identify *θ* from case counts; structural identification of *θ* from *O*_1_ requires knowing *both p* and Λ (or *S*(0)). Second, adding longitudinal seroprevalence proportion 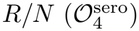 identifies (*θ, γ*_*S*_, *δ*) even when *N* (0) is unknown, leaving only the 1D reporting–population gauge (iii), and pairing *R/N* with a census anchor *N* (0) (or Λ) identifies all eight human parameters (including *p*) and all four human initial states without environmental sampling.

## 5 Numerical studies: growth-rate bias, practical identifiability and multi-wave waning immunity

### 5.1 Baseline biological rates, symmetry checks, and growth-rate bias

Table 4 specifies our illustrative biological parameter set. At these values, *a*_*A*_ = 0.20004 day^*−*1^, *a*_*S*_ = 0.14790 day^*−*1^ (*a*_*A*_*/a*_*S*_ = 1.352), *c* = 0.25 day^*−*1^, *w*_*A*_ = 0.4251, *w*_*S*_ = 0.5749, and the mean generation interval is *T*_*g*_ = 1*/c* + *w*_*A*_*/a*_*A*_ + *w*_*S*_*/a*_*S*_ = 10.01 days. Numerical integration (deSolve::ode and high-precision Runge–Kutta, tolerances 10^*−*9^*/*10^*−*10^ verified against 10^*−*12^*/*10^*−*13^) confirms every analytical invariance of Sections 3–4 under the scaled discrepancy metric 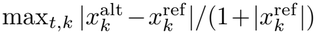: Proposition 2 in both ordering regimes (*a*_*A*_ *> a*_*S*_: 3.7 × 10^*−*12^; reverse regime *a*_*S*_ = 0.40 *> a*_*A*_ = 0.12: 2.8 × 10^*−*13^), Proposition 3 (7.0 × 10^*−*11^), Proposition 4 (*κ* = 10: 4.9 × 10^*−*11^), Proposition 5 (1.2 × 10^*−*12^ to 1.4 × 10^*−*11^), and all four discrete pole-permutation tuples of Proposition 6 (8.1 × 10^*−*13^ to 2.9 × 10^*−*12^).

Figure 3 quantifies (16) across early growth rates *r* ∈ [0, 0.42] day^*−*1^, marking both the empirical Cameroonian growth rates of Section 6 and the high- ℛ_0_ testbed (*r* = 0.371 day^*−*1^, ℛ_0_ = 7.9383). At the empirical Far North 2014 growth rate (*r* = 0.072 day^*−*1^), replacing the serial convolution kernel *g* (*T*_*g*_ = 10.01 days) with a single exponential 1 + *rT*_*g*_ biases 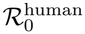 downward by −6.6% (all-symptomatic bias +4.0%), while the split-generation quantity 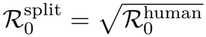 lies −26.4% below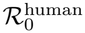. At the faster Centre 2023 growth rate (*r* = 0.182 day ^−1^), the single-exponential bias widens to −21.5% (+7.1% all-symptomatic) and the split-convention gap reaches − 47.2%. In the extreme testbed regime (*r* = 0.371 day^*−*1^, doubling time 1.9 days), these figures reach − 40.6%, +9.7%, and − 64.5%, respectively. Thus the relative sensitivity to generation-interval assumptions increases steeply with *r*, directly anticipating the contrast between the slow and fast Cameroonian outbreaks in Section 6.

**Figure 3.**
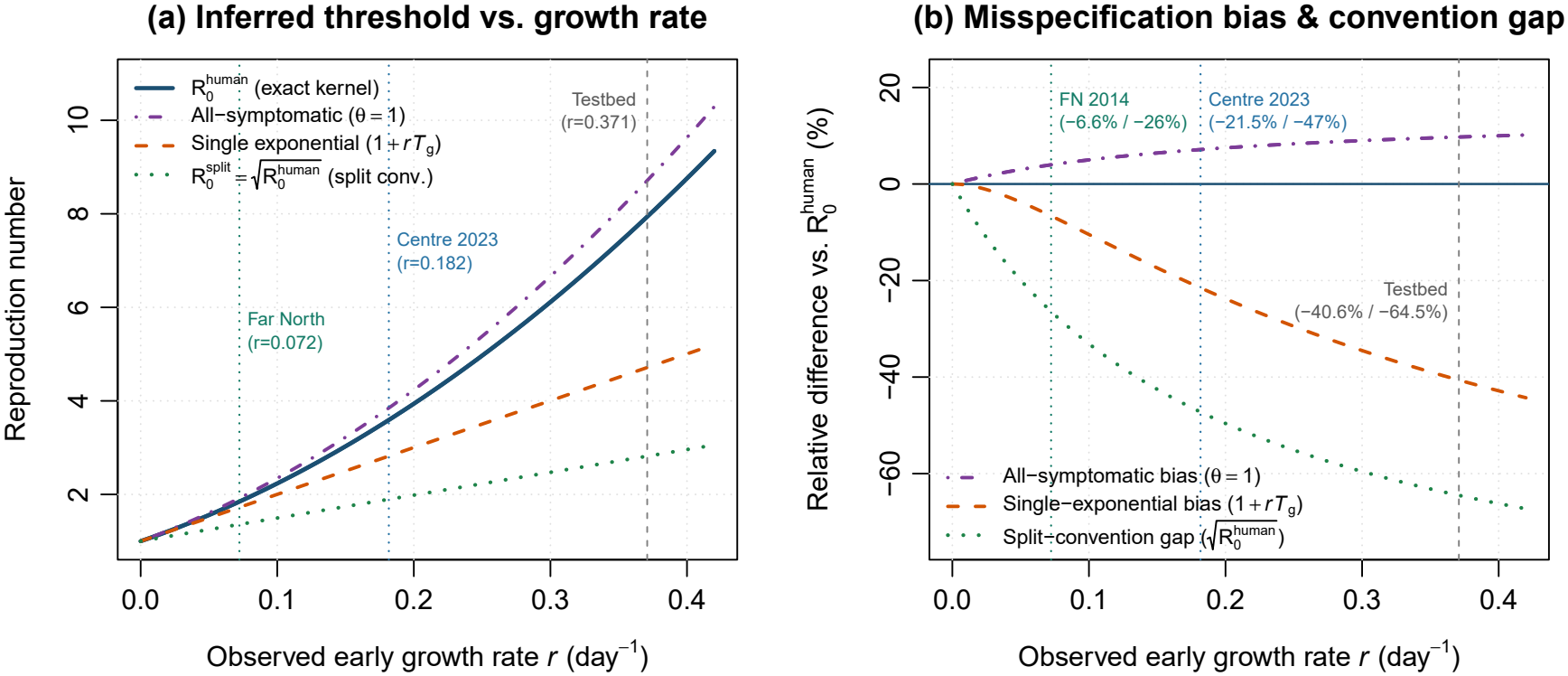
Generation-interval misspecification bias and convention discrepancy in (16) across early growth rates *r*, marking the empirical Far North 2014 (*r* = 0.072 day^*−*1^) and Centre 2023 (*r* = 0.182 day^*−*1^) waves alongside the high-ℛ_0_ testbed (*r* = 0.371 day^*−*1^). (a) 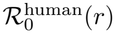 versus the all-symptomatic limit (*θ* = 1), matched single-exponential 1 + *rT*_*g*_ (*T*_*g*_ = 10.01 days [13]), and split-generation 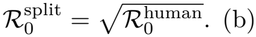 Relative difference (%) versus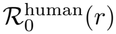.

### 5.2 Practical identifiability: conditional *R*_eff_ (0), FIM–MC reconciliation, and multi-wave waning immunity

#### Realistic outbreak design

We simulate a partially susceptible population of size *N*_0_ = *S*^0^ = Λ*/μ* = 500,000 with *S*(0) = 0.40 *S*^0^ = 200,000 and *R*(0) = 0.60 *S*^0^ = 300,000 (60% pre-existing immunity, permanent immunity *ω* = 0), *β* = 0.18 day^*−*1^, initial infection seed (*I*_*A*_, *I*_*S*_, *B*_*v*_)(0) = (40, 15, 300), *p* = 0.30, and remaining biological rates from Table 4 over *T* = 240 days. This produces ℛ _0_ = 3.175, ℛ _eff_(0) = 1.270, *r*_eff_ = 0.0255 day^*−*1^, a peak of 38.4 reported cases/day on day 140, and a symptomatic attack rate of 3.65% of *N*_0_ (14.6% total infections). Daily reported cases follow an overdispersed Negative Binomial law *Y*_*t*_ ∼ NegBin (*y*_1_(*t*), *ϕ*) with *ϕ* = 20.

#### Conditional estimation of ℛ _eff_(0) versus robust *r*_eff_

Our matched estimation problem solves the same five-parameter problem in both Fisher information and Monte Carlo:

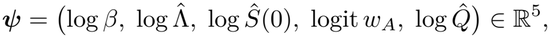

With 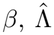, and 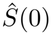 free while (*c, a*_*A*_, *a*_*S*_) (fixing the generation-interval kernel up to *w*_*A*_) are held at their baseline values, and *ϕ* = 20 is held fixed (note that in the mean–dispersion Negative Binomial parameterization, the cross-Fisher block vanishes identically, E[− *∂*^2^*ℓ/∂****ψ****∂ϕ*] = **0**, so jointly estimating *ϕ* as in Section 6 leaves asymptotic Cramér–Rao bounds on ***ψ*** invariant). To avoid finite-difference error at high condition numbers, Fisher information matrices, continuation profile likelihoods [18], and L-BFGS-B optimizations use forward sensitivity ODEs and analytic Negative Binomial gradients compiled in C (`c_kernels.py, practical_identifiability_mc300.py`).

The precision of ℛ_eff_(0) in this five-parameter problem is **conditional on fixing** (*c, a*_*A*_, *a*_*S*_), since ℛ _eff_(0) ≈ 1 + *r*_eff_*T*_*g*_ (1 + 0.0255 ×10.01 ≈ 1.26 vs. true 1.27). When (*c, a*_*A*_, *a*_*S*_) are also freed (the eight-parameter observable problem), the FIM condition number rises from 5.45 ×10^7^ to 1.75 ×10^10^: SD(log ℛ _eff_(0)) degrades to 1.20 (and remains 0.43 even with *w*_*A*_ fixed) owing to generation-time tradeoffs, while SD(logit *w*_*A*_) = 223, leaving **only** *r*_eff_ **moderately constrained (**RSE = 32.7%) [13]. Case data alone therefore constrain *r*_eff_, whereas recovering ℛ _eff_(0) requires an external generation-interval assumption.

#### Reconciling FIM, profile likelihoods, and Monte Carlo

Figures 4(a)–(b) display the five-parameter FIM across *a*_*A*_*/a*_*S*_ ∈ [1.08, 5.0]. At baseline (*a*_*A*_*/a*_*S*_ = 1.352, *T* = 240 d), the unconstrained linear FIM gives *κ*(*I*) = 5.45 ×10^7^, SD(log ℛ _0_) = 12.68, SD(logit *w*_*A*_) = 9.57, and SD(log ℛ_eff_(0)) = 0.139.

**Figure 4.**
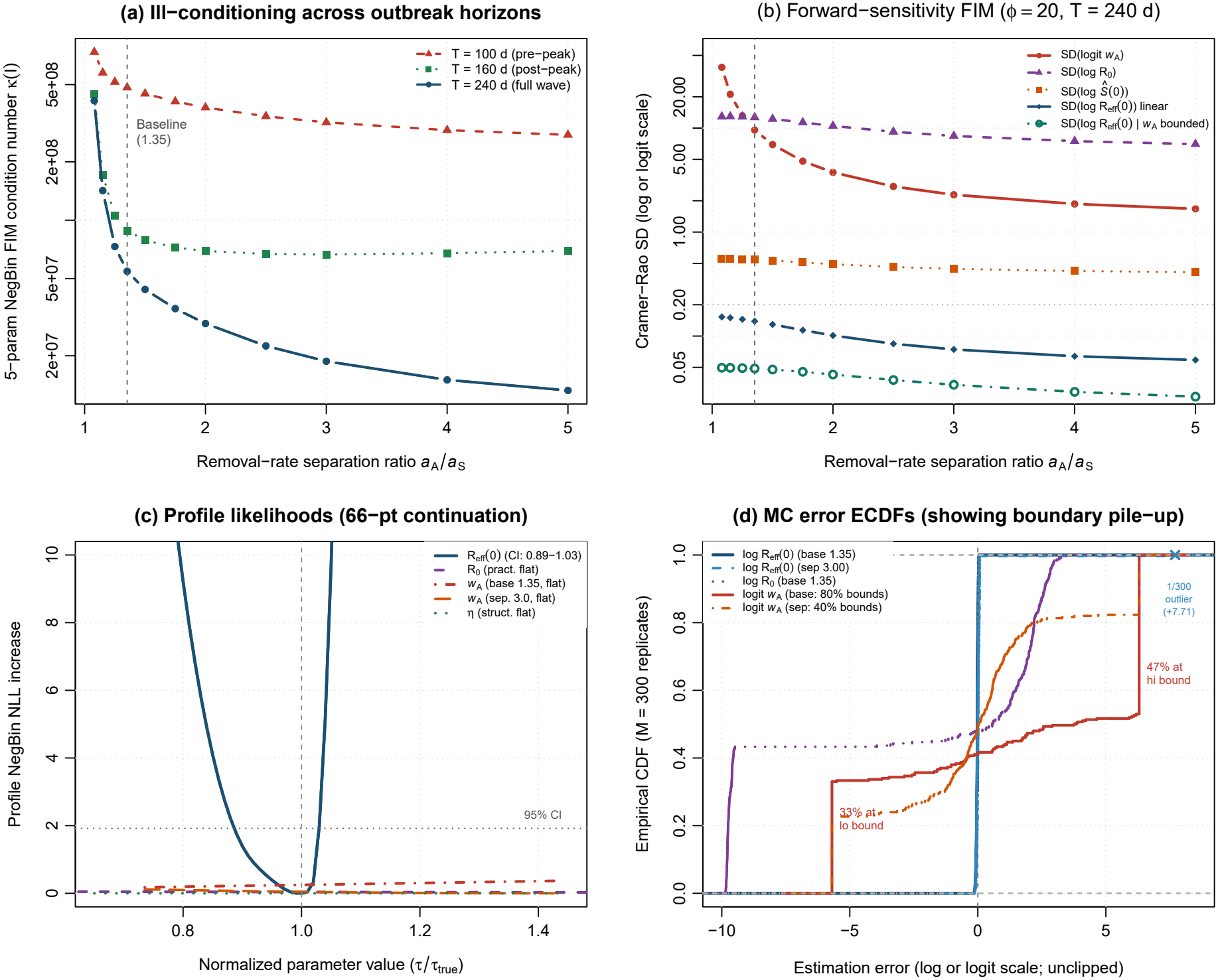
Matched five-parameter practical identifiability under Negative Binomial surveillance (*ϕ* = 20, *N*_0_ = *S*^0^ = 500,000, *S*(0) = 0.40 *S*^0^, *R*(0) = 0.60 *S*^0^, free (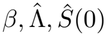, logit *w*_*A*_,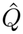) with fixed (*c, a*_*A*_, *a*_*S*_)). (a) FIM condition number *κ*(*ℐ*). (b) Unconstrained linear versus bounded-*w*_*A*_ Cramér–Rao SDs at *T* = 240 d. (c) Verified 66-point continuation profile likelihoods contrasting sharp asymmetric conditional ℛ_eff_(0) ([0.89, 1.03]) against flat ℛ_0_, *w*_*A*_, and structurally flat *η*. (d) Unclipped empirical CDFs of multi-start MC errors (*M* = 300*/*300), directly showing bimodal boundary jumps on logit *w*_*A*_ (80% at baseline, 40% separated) and the single 1*/*300 separated-regime outlier (+7.71).

This linear Cramér–Rao bound (0.139) is nearly three times wider than both the verified 66-point continuation profile likelihood width (95% CI [0.89, 1.03] ℛ_eff_(0), half-width ≈7.0% or SD ≈0.035– 0.05, Figure 4c) and the Monte Carlo dispersion (SD(log ℛ_eff_(0)) = 0.034, relative IQR 4.0%, Table 5). Sensitivity decomposition explains both the width reduction and the pronounced asymmetry of Figure 4(c):

**Table 5:** Multi-start Monte Carlo practical identifiability (*M* = 300*/*300 valid Negative Binomial replicates, 6 random starts/replicate, *ϕ* = 20, *T* = 240 d, *p* = 0.30, fixed (*c, a*_*A*_, *a*_*S*_)). Coverage is likelihood-ratio profile 95% CI coverage (2Δ*ℓ*≤ 3.8415). For logit *w*_*A*_, bias, IQR, and SD are additive; for positive quantities, bias and IQR are relative (%) and SD_log_ is on the natural-log scale. Parentheses in the separated regime report trimmed SD_log_ excluding 1*/*300 divergent outlier 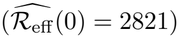.

| **Regime** | **Qty.** | **True** | **Median** | **Bias** | **IQR** | SD<sub>log /logit</sub> | **Prof. 95% cov.** | **Valid** |
|---|---|---|---|---|---|---|---|---|
| Baseline (*a<sub>A</sub>*/*a<sub>S</sub>* = 1.35) | Cond. ℛ<sub>eff</sub>(0) | 1.270 | 1.245 | −2.0% | 4.0% | 0.034 | 99.0% | 300/300 |
|  | *r*<sub>eff</sub> (d<sup>−1</sup>) | 0.0255 | 0.0245 | −3.7% | 17.7% | 0.168 | — | 300/300 |
|  | ℛ<sub>0</sub> | 3.175 | 5.594 | +76.2% | 826.8% | 5.736 | 96.3% | 300/300 |
|  | *w<sub>A</sub>* | 0.425 | 0.971 | +128.3% | 234.1% | — | 100.0% | 300/300 |
|  | logit *w<sub>A</sub>* | −0.302 | +3.497 | +3.80 | 12.00 | 5.424 | 100.0% | 300/300 |
| Separated (*a<sub>A</sub>*/*a<sub>S</sub>* = 3.00) | Cond. ℛ<sub>eff</sub>(0) | 1.270 | 1.258 | −1.0% | 7.9% | 0.448 (0.045<sup>*</sup>) | 98.7% | 300/300 |
|  | *r*<sub>eff</sub> (d<sup>−1</sup>) | 0.0292 | 0.0287 | −1.6% | 10.6% | 0.265 (0.098<sup>*</sup>) | — | 300/300 |
|  | ℛ<sub>0</sub> | 3.175 | 1.601 | −49.6% | 558.2% | 5.637 | 98.0% | 300/300 |
|  | *w<sub>A</sub>* | 0.425 | 0.432 | +1.5% | 169.6% | — | 98.7% | 300/300 |
|  | logit *w<sub>A</sub>* | −0.302 | −0.276 | +0.03 | 4.29 | 3.949 | 98.7% | 300/300 |

- In the linear FIM, Corr(log ℛ_eff_(0), logit *w*_*A*_) = −0.936, so the quadratic approximation extrapolates logit *w*_*A*_ by ±9.57, linearly projecting *w*_*A*_ by ±2.34 outside (0, 1). In the nonlinear model, *w*_*A*_ ∈ (0, 1) restricts *T*_*g*_(*w*_*A*_) to [9.00, 10.76] days and caps the induced shift in ℛ_eff_(0) to ±2.2%. Conditioning the FIM on bounded *w*_*A*_ yields SD(log ℛ_eff_(0) | *w*_*A*_ bounded) = 0.049 (teal curve in Figure 4b), matching the profile scale.
- The right branch of the ℛ _eff_(0) profile rises much more steeply than the left branch ([0.89, 1.03]) because positive recruitment 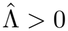 can partially offset lower ℛ _eff_(0) by replenishing susceptibles during the wave, whereas 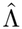 cannot become negative to offset oversized ℛ_eff_(0) under a fixed initial infection seed. Enforcing positivity and box bounds on 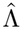 and logit *w*_*A*_ likewise yields a constrained finite-sample MLE with small negative median bias (− 2.0%) whose empirical SD (0.034) sits slightly below the unbiased bounded Cramér–Rao scale (0.049).

#### Multi-start Monte Carlo, boundary pile-up of *w*_*A*_, outliers, and free initial seed

Table 5 and Figure 4(d) summarize *M* = 300*/*300 converged Negative Binomial replicates optimized from six broad random starts per replicate (log 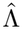 perturbed across 5 orders of magnitude, logit *w*_*A*_ ∈ [−4, 4], box | logit *w*_*A*_| ≤ 6.0):

- *Conditional ℛ*_eff_(0) *and r*_eff_: Accurately recovered in both regimes (median biases −2.0% and −1.0% for ℛ_eff_(0); relative IQRs 4.0% and 7.9%; profile 95% CI coverage 98.7–99.0%). In the separated regime, 1*/*300 replicate converged to a divergent boundary optimum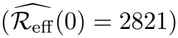, inflating raw SD_log_ to 0.448 (and 0.265 for *r*_eff_); excluding this single outlier gives trimmed SD_log_ = 0.045 for ℛ_eff_(0) and 0.098 for *r*_eff_, consistent with the reported IQRs.
- *Free initial infection seed:* Freeing a shared initial seed multiplier *s*_init_ (six-parameter problem) increases MC SD(log ℛ _eff_(0)) only mildly from 0.034 to 0.039 (relative IQR 5.0%; bounded-*w*_*A*_ FIM 0.055, or 0.074 freeing (*z*_*A*_, *z*_*S*_, *b*_*v*_)(0) independently).
- *Unidentifiable ℛ* _0_ *and bimodal boundary pile-up of w*_*A*_: ℛ _0_ exhibits relative IQRs of 827% and 558% (SD_log_ ≈ 5.7). Because the profile on *w*_*A*_ ∈ (0, 1) is nearly flat (Δ*ℓ*≤ 0.40), 80.0% of baseline MLEs pile up at the two box boundaries (47.0% at +6, 33.0% at − 6; logit IQR = 12.00). Sensitivity checks widening the box from | logit *w*_*A*_ | ≤4.5 to 8.0 confirm that boundary pile-up is invariant to box width (88–92% in 60-replicate runs) and reflects likelihood flatness rather than directional bias. Even at *a*_*A*_*/a*_*S*_ = 3.00, 40.3% of MLEs hit boundaries and the logit IQR remains 4.29 (*w*_*A*_ ∈ [0.08, 0.85]).
- *Practical CRB of θ under demographic anchors:* Although Table 2 shows that *O*_1_ + known (*p*, Λ) structurally identifies 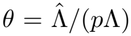, our five-parameter FIM yields 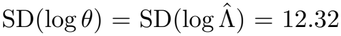 (9.46 with *w*_*A*_ bounded), making it practically unidentifiable over a single wave. Knowing (*p, S*(0)) yields SD(log *θ*) = SD(log *Ŝ*(0)) = 0.543 (0.534 with *w*_*A*_ bounded), providing moderate precision only when initial susceptibility *S*(0) is already known externally.

#### Multi-wave waning immunity: singular-value bounds and nonlinear continuation profiles

Because inverting ill-conditioned Fisher matrices (*κ*(*ℐ*) *>* 10^13^) amplifies floating-point round-off, we evaluate the 12-parameter reduced waning-immunity model (7) (*ω* = 1*/*1095 day^*−*1^) using **normalized singular values** *σ*_*k*_*/σ*_1_ of *W* ^1*/*2^*S*, QR-orthogonalized residual norms ∥ *v*_*⊥*_∥ (giving Cramér–Rao lower bounds SD ≥1*/*∥ *v*_*⊥*_∥ without matrix inversion), and **nonlinear continuation profile likelihoods** [18] (`waning_multiwave_profiles.py`), contrasting autonomous (*ε* = 0) and seasonally forced (*ε* = 0.45 in (8)) series:

- *Single wave (T* = 240 *d, ε* = 0, *ωT* = 0.22): Only 5*/*12 normalized singular values exceed 10^*−*3^; the smallest three fall to 5.6 × 10^*−*6^–3.7 × 10^*−*9^. In the idealized seven-parameter subset fixing 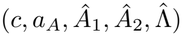, Cramér–Rao bounds for (*γ*_*S*_, *δ, θ, ω*) remain 51–3974, as expected when *ωT* ≪ 1.
- *Multi-wave seasonal series (T* = 1825 *d [5 waves, ωT* = 1.67*] and T* = 3650 *d [10 waves, ωT* = 3.33*], known ε* = 0.45): In the seven-parameter subset, Cramér–Rao lower bounds drop to SD(log *ω*) ≥ 0.08 (5 years) and 0.05 (10 years), and SD(log *γ*_*S*_) ≥ 0.12–0.18, whereas the smallest three normalized singular values of the 12-parameter system stay at 1.9× 10^*−*5^–1.8 × 10^*−*6^ and Cramér–Rao bounds remain SD(logit *θ*) ≥ 4.42 and SD(log *δ*) ≥ 3.41 even across ten annual waves. Direct nonlinear continuation profiles on a five-year Negative Binomial realization (*ϕ* = 20, Figure 5) corroborate these linear bounds: inter-wave susceptible replenishment constrains ω accurately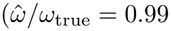, curved 95% profile CI [0.84, 1.14] *ω*_true_, max Δ*ℓ* = 40.7), whereas the profiles for *θ* (max Δ*ℓ* = 0.31 across *θ* ∈ [0.14, 0.41]) and *δ* (max Δ*ℓ* = 0.0014 across [0.55, 1.65] *δ*_true_) remain practically flat.

**Figure 5.**
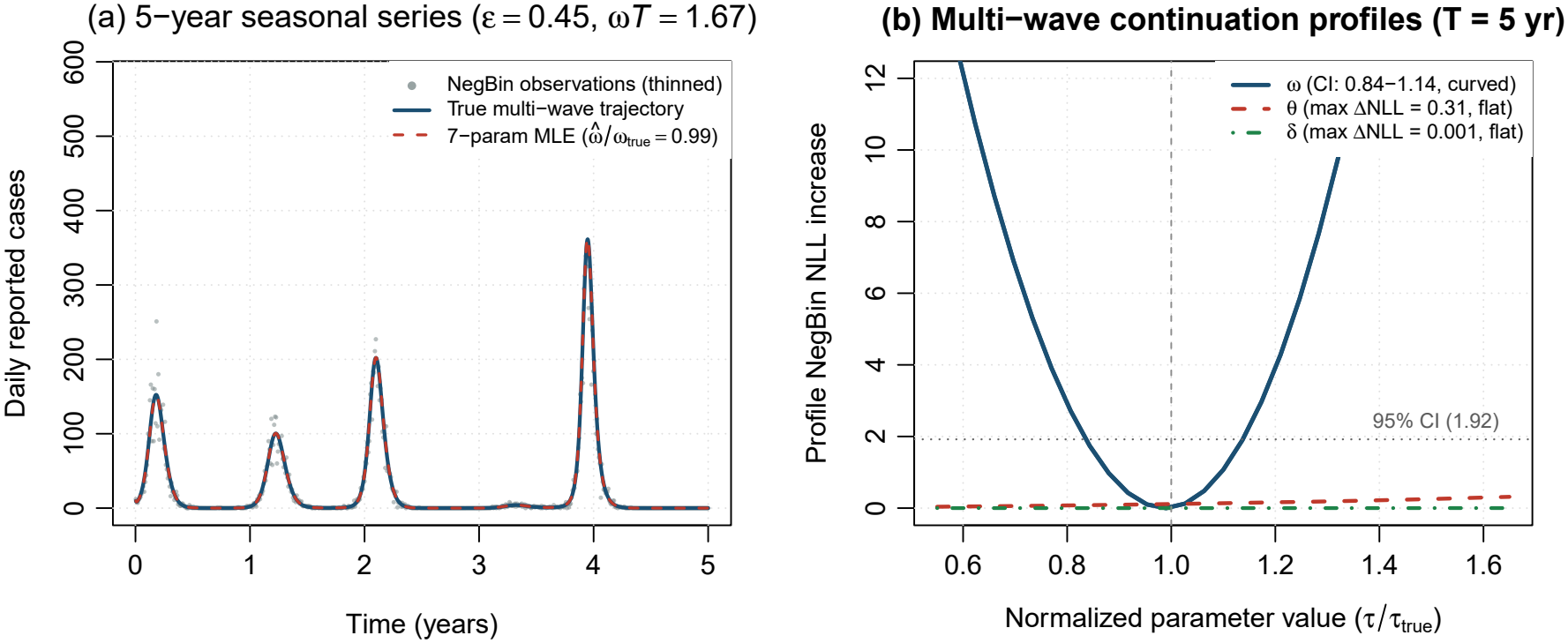
Multi-wave waning-immunity identifiability over a five-year seasonally forced Negative Binomial series (*T* = 1825 d, *ε* = 0.45, *ω*_true_ = 1*/*1095 day^*−*1^, *ϕ* = 20, seven-parameter subset freeing 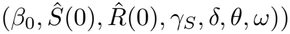. (a) Simulated Negative Binomial daily counts, true trajectory, and seven-parameter MLE 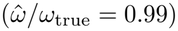. (b) Continuation profile likelihoods contrasting the curved, identifiable profile of *ω* (95% CI [0.84, 1.14] *ω*_true_) against practically flat profiles for *θ* (max Δ*ℓ* = 0.31) and *δ* (max Δ*ℓ* = 0.001).

## 6 Empirical illustration: two Cameroonian cholera outbreaks

To illustrate how the reduced observable parameterization (19) behaves on real weekly surveillance data, we apply it to two uninterrupted regional cholera outbreaks from Cameroon’s national surveillance database (2004–2023), spanning distinct ecological zones and decades:

1. **Centre Region (Köppen tropical savanna zone** `Aw`**), 2023:** epidemiological weeks 11–51 (12 March–17 December 2023; 41 consecutive non-zero weeks, 100% weekly completeness, 4,666 suspected cases, peak 513/week in W20).
2. **Far North (Extrême-Nord) Region, 2014:** epidemiological weeks 17–45 (23 April–5 November 2014; 29 consecutive non-zero weeks, 100% weekly completeness, 2,834 suspected cases, peak 301/week in W32).

Weekly expected cases are computed by integrating (19) over each 7-day interval 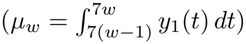 under a Negative Binomial observation model with free overdispersion *ϕ* and free initial seed scale *s*_init_; full screening criteria and optimization settings are detailed in Appendix A.

To examine whether weekly case counts contain information about the asymptomatic shedding weight *w*_*A*_, we compare the maximized Negative Binomial log-likelihood with *w*_*A*_ fixed at a single-pole boundary (*w*_*A*_ ∈{0, 1}, 6 free parameters) versus *w*_*A*_ ∈ (0, 1) free (7 parameters), noting explicitly that because *w*_*A*_ lies on the boundary and (*c, a*_*A*_, *a*_*S*_) are held fixed by the priors, standard *χ*^2^ likelihood-ratio asymptotics do not apply and a full structural kernel test would require freeing (*a*_*A*_, *a*_*S*_) as well. To illustrate sensitivity to generation-interval assumptions without evaluating 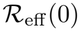 at an arbitrary boundary MLE of *w*_*A*_, we compute conditional 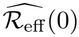 at fixed *w*_*A*_ = 0.50 (alongside the full sensitivity range across *w*_*A*_∈ [0, 1]) under three *illustrative* generation-interval priors spanning *T*_*g*_ = 5.04, 7.35, and 9.88 days (the last matching Table 4 exit rates; for context, Phelps et al. [25] estimated a mean serial interval of 3.7 days [95% CI 2.9–4.7 days] and ℛ_0_ ∈ [1.7, 2.6] for short-cycle household and hospital chains in 1853 Danish outbreaks, whereas environmental reservoir persistence can lengthen effective generation times). Goodness of fit is evaluated via Dunn–Smyth randomized quantile residuals [29] (Shapiro–Wilk normality and lag-1 autocorrelation 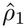).

Table 6 and Figure 6 are consistent with the theoretical and synthetic results across both regions, while highlighting important empirical caveats:

**Figure 6.**
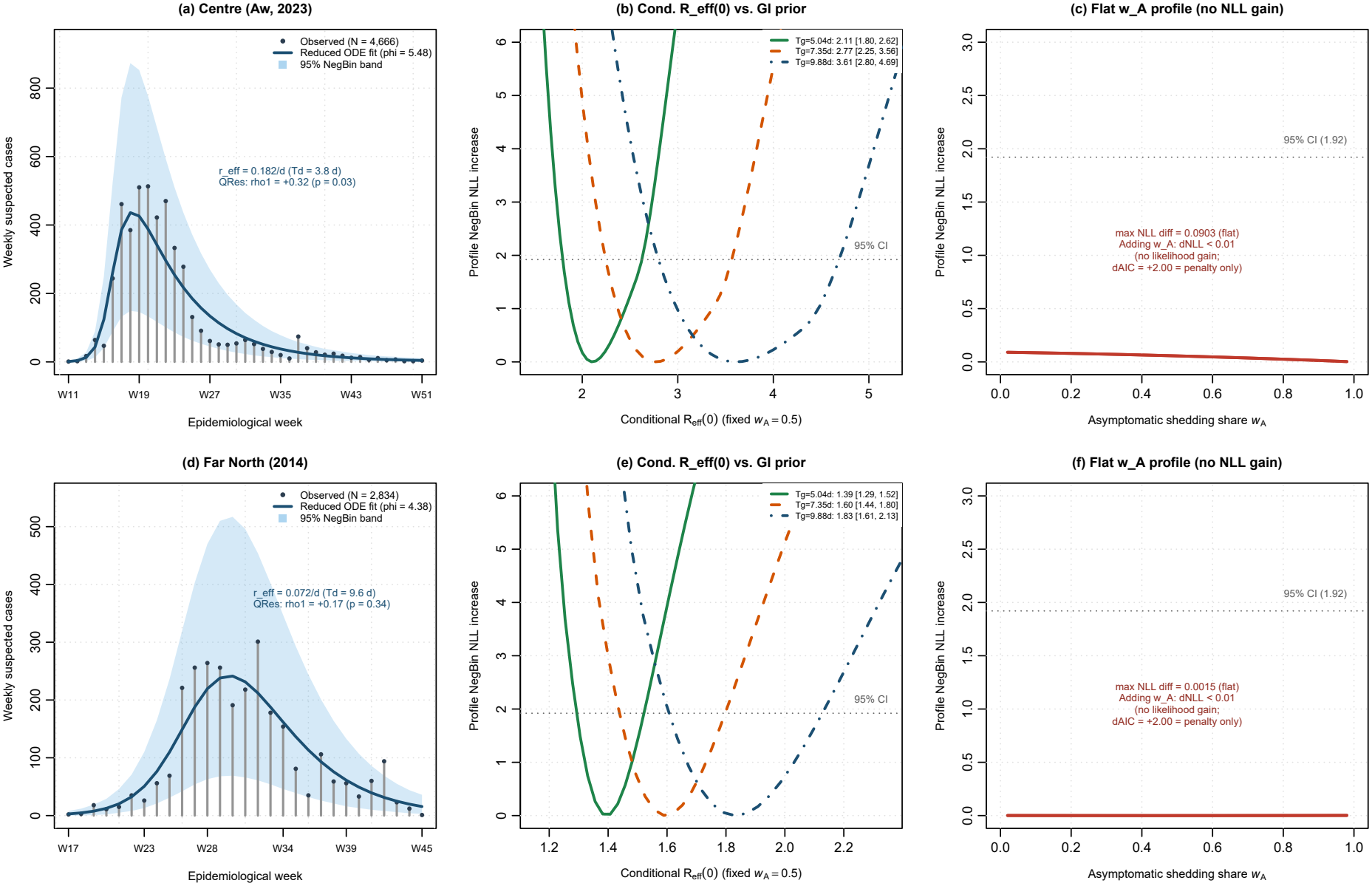
Empirical illustration of the reduced observable ODE (19) on two Cameroonian outbreaks: Centre Region 2023 (top row, panels a–c) and Far North Region 2014 (bottom row, panels d–f). (a, d) Weekly observed cases versus Short-GI NegBin fit (*w*_*A*_ = 0.50) and 95% predictive band, with Dunn–Smyth quantile-residual lag-1 autocorrelation 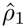. (b, e) Conditional ℛ _eff_(0) profile likelihoods on their natural scale across the three illustrative generation-interval priors (*T*_*g*_ = 5.04, 7.35, 9.88 d). (c, f) Flat profile likelihoods for *w*_*A*_ ∈ [0.02, 0.98], showing virtually identical maximized likelihoods with or without *w*_*A*_ (ΔNLL *<* 0.01; ΔAIC = +2.00 reflects only the parameter penalty).

**Table 6:** Reduced observable ODE (19) fits to two Cameroonian cholera outbreaks across three illustrative generation-interval priors (fixed *w*_*A*_ = 0.50; sensitivity range across *w*_*A*_ ∈ [0, 1] shown). In both outbreaks, 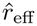 is invariant across priors, conditional 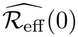 shifts with *T*_*g*_, and freeing *w*_*A*_ yields virtually no likelihood gain (ΔNLL = NLL_1p_ − NLL_2p_ *<* 0.01; hence ΔAIC = +2.00 reflects only the extra-parameter penalty).

| **Prior** | *T<sub>g</sub>* **(d)** | **NLL** | $\hat{\phi}$ | $\hat{r}_{\mathrm{eff}}$ **(d<sup>−1</sup>, 95% CI)** | *T<sub>d</sub>* | **Cond.** $\widehat{\mathcal{R}_{\mathrm{eff}}}(0)$ **(95% CI)** | *w<sub>A</sub>* ∈ [0, 1] | ΔNLL | $\hat{\rho}_1$ **(***p*<sub>LB</sub>**)** |
|---|---|---|---|---|---|---|---|---|---|
| *Centre Region (climate zone Aw, 2023; 41 consecutive weeks, N =* 4,666 *suspected cases)* |  |  |  |  |  |  |  |  |  |
| Short GI | 5.04 | 177.03 | 5.48 | 0.182 [0.137, 0.250] | 3.8 d | 2.11 [1.80, 2.62] | 1.98–2.25 | < 0.001 | +0.32 (0.03) |
| Moderate GI | 7.35 | 177.15 | 5.44 | 0.184 [0.138, 0.246] | 3.8 d | 2.77 [2.25, 3.56] | 2.54–3.04 | < 0.001 | +0.32 (0.03) |
| Baseline GI (Tab. 4) | 9.88 | 177.25 | 5.40 | 0.185 [0.138, 0.240] | 3.7 d | 3.61 [2.80, 4.69] | 3.34–3.92 | < 0.001 | +0.33 (0.03) |
| *Far North Region (2014; 29 consecutive weeks, N =* 2,834 *suspected cases)* |  |  |  |  |  |  |  |  |  |
| Short GI | 5.04 | 136.94 | 4.38 | 0.072 [0.055, 0.094] | 9.6 d | 1.39 [1.29, 1.52] | 1.35–1.44 | < 0.001 | +0.17 (0.34) |
| Moderate GI | 7.35 | 136.95 | 4.38 | 0.072 [0.055, 0.094] | 9.6 d | 1.60 [1.44, 1.80] | 1.52–1.67 | < 0.001 | +0.17 (0.34) |
| Baseline GI (Tab. 4) | 9.88 | 136.95 | 4.38 | 0.072 [0.055, 0.094] | 9.6 d | 1.83 [1.61, 2.13] | 1.75–1.92 | 0.001 | +0.17 (0.34) |

1. *Zero empirical information on w*_*A*_: On both outbreaks and under all three priors, the maximized log-likelihood is virtually identical with or without *w*_*A*_ (ΔNLL ≤ 0.001; flat profiles with max Δ*ℓ* = 0.090 in Centre 2023 and 0.0015 in Far North 2014). Adding *w*_*A*_ thus introduces a free parameter with no likelihood benefit (ΔAIC = +2.00 reflects purely the parameter penalty rather than statistical evidence against two-exponential shedding).
2. *Invariant r*_eff_ *and generation-interval dependence of R*_eff_(0): Fit quality is indistinguishable across priors (ΔNLL ≤ 0.22 in Centre 2023; ≤ 0.01 in Far North 2014) and 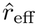 is invariant (0.182– 0.185 day^*−*1^ in Centre 2023; 0.072 day^*−*1^ in Far North 2014). Consistent with Figure 3, the faster Centre 2023 wave (*T*_*d*_ = 3.8 d) exhibits steeper relative sensitivity of conditional 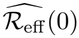 to *T*_*g*_ (2.11 →3.61, +71%) than the slower Far North 2014 wave (*T*_*d*_ = 9.6 d; 1.39 →1.83, +32%). Moreover, a 3.8-day doubling time aligns more plausibly with a shorter effective generation time (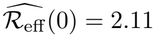, closer to short-cycle cholera serial intervals [25]) than with the 9.88-day environmental baseline 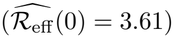.
3. *Goodness of fit, structural discrepancies, and Far North window sensitivity:* Dunn–Smyth quantile residuals pass Shapiro–Wilk normality in both outbreaks (*p* = 0.39 and *p* = 0.19). However, visual containment inside the 95% predictive band is a weak diagnostic because strong overdispersion (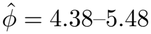) yields wide bands (≈ 150–870 cases/week at peak in Centre 2023). Closer inspection reveals clear structural residuals: in Centre 2023 (Figure 6a), the autonomous ODE under-estimates the observed peak (≈436 vs. 513 cases/week) and smooths a W19–W23 shoulder, consistent with modest positive lag-1 autocorrelation (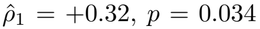). In Far North 2014 (Figure 6d), weekly counts jump abruptly from 69 (W25) to 221 (W26) before plateauing near 250, a discontinuity directly traceable in the district-level surveillance records to spatial spillover into adjacent Hina Health District entering in W26 (406 cases across W26–W42), which the regional ODE smooths into a symmetric bell curve (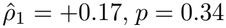). Sensitivity fits on Far North 2014 confirm that excluding the single W26 jump leaves estimates nearly unchanged (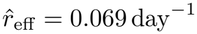, *T*_*d*_ = 10.0 d, Short-GI 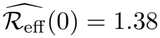), whereas shifting the onset window forward to W20–W45 or W22–W45 increases 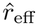 to 0.083–0.089 day^−1^ (*T*_*d*_ = 7.8–8.4 d,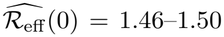). Because the autonomous ODE attributes epidemic turnover solely to susceptible depletion, unmodelled interventions, seasonality, or spatial heterogeneity limit mechanical interpretation of 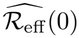.
4. *Robustness at the focal health-district scale (ruling out spatial aggregation artifacts):* Because summing weekly notifications across ≈ 30 districts could smooth asynchronous sub-waves, we replicated the entire fitting and profiling protocol on the single dominant focal health district of each epidemic: **Djoungolo Health District** in urban Yaoundé (Centre, 2023, W13–W33; 21 consecutive weeks, 2,647 cases, 56.7% of regional cases) and **Mogodé Health District** in Mayo-Tsanaga (Far North, 2014, W17–W45; 29 consecutive weeks, 1,210 cases, 42.7% of regional cases), both of which independently satisfy all four screening criteria (Electronic Supplementary Material S1, Table S1 and Figure S6). At the single-district scale, freeing *w*_*A*_ again yields virtually zero likelihood gain across all priors (ΔNLL ≤0.002 in Djoungolo, max Δ*ℓ* ≤0.036; ΔNLL = 0.000 in Mogodé, max Δ*ℓ* ≤0.42 ≪ 1.92). In Mogodé, isolating the primary focus from the W26 Hina spillover tightens overdispersion threefold (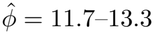 vs. 4.38 regionally) while preserving 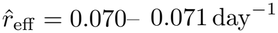 (*T*_*d*_ = 9.7–10.0 d) and conditional 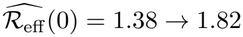 to within 2% of the regional estimates. In Djoungolo (entering in W13 after early rural seeding in Obala during W11–W12), 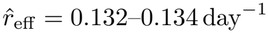 (*T*_*d*_ = 5.2–5.3 d,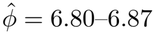) is again prior-invariant while conditional 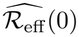 shifts by +54% (1.77 →2.73). Thus flat *w*_*A*_ profiles and generation-interval sensitivity hold identically at the operational district level.

## 7 Discussion

### Structural versus practical limits of clinical cholera surveillance

This study delineates a clear boundary between structural and practical identifiability under routine case surveillance. Structurally, under permanent immunity (*ω* = 0) and unknown reporting *p*, reported cases *p j*_*S*_ cannot identify the asymptomatic fraction 1 − *θ* (Proposition 5) and, by linear realization equivalence [16, 17] across both *a*_*A*_ *> a*_*S*_ and antibiotic-shortened *a*_*S*_ *> a*_*A*_, cannot distinguish parallel asymptomatic carriers from two-stage biphasic shedding in an all-symptomatic population (Proposition 2). Only the rational transfer function (22) is visible; Proposition 6 proves that every generic parameter vector admits an exact four-to-one discrete fibre of positive pole permutations generating identical nonlinear incidence curves *y*_1_(*t*), leaving ℛ_0_ and ℛ_eff_(0) globally invariant while rendering *w*_*A*_ only locally identifiable.

Practically, the constraints tighten further. In partially susceptible outbreaks with unknown 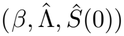, demographic replenishment 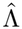 is negligible over a single wave (*μT <* 1%), producing a flat profile for ℛ _0_ [18]. Freeing (*c, a*_*A*_, *a*_*S*_) shows that only the early growth rate *r*_eff_ is constrained without generation-interval assumptions, whereas ℛ _eff_(0) is well constrained only conditionally on an assumed generation-interval kernel [13]. Reconciling FIM, continuation profile likelihoods, and multi-start Monte Carlo (*M* = 300) also highlights two methodological cautions: linearizing a non-identifiable bounded parameter (logit *w*_*A*_) can inflate unconstrained Cramér–Rao bounds by 3× relative to true nonlinear profile uncertainty, and flat profiles on bounded probabilities induce bimodal boundary pile-up rather than genuine directional bias.

### Relation to the generation-interval and cholera-identifiability literature

Our supporting global stability results (Electronic Supplementary Material S1, Section S4) sit within established differential-infectivity cholera theory [20, 21, 22], and our excretion-kernel analysis builds on [24, 13]. Evaluated at the empirical Cameroonian growth rates (Figure 3), replacing the serial human–reservoir kernel with a single exponential biases 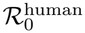 downward by −6.6% at *r* = 0.072 day^*−*1^ (Far North 2014) and −21.5% at *r* = 0.182 day^*−*1^ (Centre 2023), while conflating split-generation 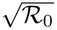 with 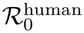 produces gaps of − 26.4% and − 47.2%, respectively (rising to − 40.6% and − 64.5% only in the extreme high-ℛ_0_ testbed at *r* = 0.371 day^*−*1^). These more moderate empirical biases align directly with Table 6, where conditional 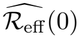 shifts by +71% across *T*_*g*_ ∈ [5.04, 9.88] days in the faster Centre 2023 wave versus +32% in the slower Far North 2014 wave.

Our findings complement Eisenberg et al. [11] and Lee et al. [12] by showing that adding parallel asymptomatic and symptomatic compartments, with or without direct short-cycle transmission (Remark 3) or hyperinfectivity attenuation (Remark 2), introduces biphasic realization equivalence and an exact four-to-one pole-swap fibre while adding a free shedding weight *w*_*A*_ with virtually no likelihood benefit (ΔNLL *<* 0.01) on weekly regional or focal-district outbreak data. Our negative practical result for *θ* under waning immunity (Figure 5) also warrants explicit comparison with King et al. [3], who inferred a high ratio of inapparent-to-clinical infections and rapid waning immunity from 50 years of monthly cholera mortality across 26 districts of Bengal. Three design differences explain this contrast: (i) King et al. [3] analysed half-century multi-district mortality series with *known demographic population denominators N* (*t*) *and birth/death rates*, eliminating the (*p*, Λ) scaling gauge; (ii) their inference relied on a stochastic model with rainfall/seasonal forcing and *rapid immunity loss* (weeks to months, yielding *ωT* ≫ 10 across 50 years rather than *ωT* ≈ 1.7–3.3 for three-year immunity over 5–10 years); and (iii) they discriminated between competing mechanistic hypotheses via model comparison rather than unconstrained simultaneous estimation of (*θ, δ, ω, p*, Λ) from incidence alone.

### Complementary measurements and surveillance design

Tables 2 and 3 specify how additional data lift symmetries. Uncalibrated water assays (*κ*_*v*_*B*_*v*_, *κ*_*nv*_*B*_*nv*_) leave concentration scale and *η*–*ρ* unresolved; calibrated assays fix *K* and environmental conversion, while *B*_*nv*_ remains dynamically neutral unless resuscitation *ν >* 0 or residual infectivity operates (Remark 2), in which case environmental rates still retain structural symmetries under *O* _1_– *O* _2_. For the asymptomatic fraction 1 −*θ*, Table 2 clarifies a subtle structural-versus-practical nuance under *ω* = 0: while *O*_1_ + known (*p*, Λ) structurally identifies 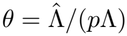, its single-wave Cramér–Rao bound is SD(log *θ*) = 12.32 (9.46 with *w*_*A*_ bounded), making it practically unusable over one outbreak. Knowing (*p, S*(0)) yields moderate precision (SD(log *θ*) = 0.54), yet determining initial susceptibility *S*(0) in an endemic population itself requires baseline serology. Longitudinal seroprevalence proportions 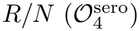 break biphasic equivalence and identify (*θ, γ*_*S*_, *δ*) directly, and pairing *R/N* with a census denominator (*N* (0) or Λ) identifies all eight human parameters (including *p*) without bacterial sampling. Beyond cholera, this contrast explains why uncalibrated environmental or wastewater pathogen monitoring cannot by itself disentangle asymptomatic shedding shares or reporting completeness across waterborne enteric infections unless anchored by longitudinal sero-epidemiology and demographic denominators.

### Practical recommendations for outbreak analysts

Four operational guidelines follow directly from our analysis: (i) when fitting single-wave clinical case counts alone, report the initial growth rate *r*_eff_ and doubling time *T*_*d*_ as primary model-robust summaries rather than ℛ_0_; (ii) whenever reporting ℛ_eff_(0), explicitly state both the assumed generation-interval distribution (mean and shape) and the next-generation counting convention (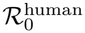 versus 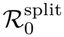), and report sensitivity across plausible generation times; (iii) avoid over-interpreting point estimates of asymptomatic shedding shares *w*_*A*_ or uncalibrated environmental decay splits (*η, ρ*) from incidence alone, checking profile likelihood flatness [18] before retaining two-exponential shedding weights; and (iv) when estimating the asymptomatic fraction 1 − *θ* is a primary study goal, pair case surveillance with longitudinal seroprevalence surveys (*R/N*) and demographic denominators (*N* (0) or Λ), or with externally validated reporting fractions *p* and baseline susceptibility *S*(0).

### Limitations

Several limitations merit note. First, our Cameroonian illustration focused on two well-resolved regional waves and their dominant focal health districts (Djoungolo and Mogodé) rather than modelling all Cameroonian districts jointly, and used illustrative rather than locally measured generation-interval priors. Second, even at the health-district scale, an autonomous homogeneous-mixing ODE neglects inter-district human mobility and hydrographic coupling [30, 31], directly evidenced by the W26 spillover into Hina Health District in 2014 and early rural seeding in Obala prior to urban amplification in Djoungolo in 2023, as well as seasonal hydroclimatic forcing [32, 33], reactive WASH or vaccination campaigns, and time-varying reporting completeness *p*(*t*). Extending these identifiability diagnostics to spatially coupled metapopulation networks is a natural next step. Third, our multi-wave waning-immunity Cramér–Rao and five-year continuation-profile analyses fixed five background rates and assumed known seasonal forcing amplitude *ε*; freeing seasonal phase/amplitude or background rates would widen *ω* uncertainty while leaving *θ* and *δ* unidentifiable. Finally, while Proposition 6 characterizes the exact discrete pole fibre analytically on (19) and our prime-field rank audit is validated on the SIWR benchmark [11], full differential-algebra elimination on extensions with waning immunity or spatial coupling via global symbolic software (e.g., SIAN [27] or `StructuralIdentifiability.jl` [28]) remains a valuable direction.

## 8 Conclusion

Examining environmental pathogen transmission through its excretion–reservoir kernel *g* = *e*^*−c·*^ * *k*, multi-stream observation maps, and multi-scale Cameroonian cholera surveillance delineates sharp limits on what clinical notifications alone can resolve. Under permanent immunity and unknown reporting *p*, symptomatic incidence *p j*_*S*_ neither identifies the asymptomatic fraction 1 − *θ* nor distinguishes parallel asymptomatic carriage from two-stage biphasic shedding across either ordering of *a*_*A*_ and *a*_*S*_. Although *p j*_*S*_ fixes ℛ _0_ globally across an exact four-to-one discrete fibre of positive pole permutations, stochastic simulations (*M* = 300) and regional and focal-district outbreak fits (ΔNLL *<* 0.01) demonstrate that case counts robustly constrain only the early growth rate *r*_eff_, determine ℛ _eff_(0) solely conditionally on an assumed generation interval, and leave ℛ_0_ and *w*_*A*_ practically flat. Feedback via waning immunity (*ωR* → *S*) enables multi-wave estimation of *ω* ([0.84, 1.14] *ω*_true_) without rescuing practical identifiability of *θ* or *δ*, whereas pairing clinical surveillance with longitudinal seroprevalence proportions *R/N* and demographic census denominators resolves all human transmission parameters without calibrated environmental assays.

### A Empirical screening, focal-district sensitivity and fitting protocol

Regional and district-level weekly cholera notification counts for Cameroon (2004–2023) were screened jointly for caseload volume (*>* 1,000 suspected cases), absence of internal zero-reporting gaps (100% non-zero weekly continuity), absence of single-week batch spikes (*<* 25% of total cases in one week), and full capture of both rise and decay without calendar truncation. At the regional scale, Centre Region 2023 (W11–W51, 41 weeks, 4,666 cases) and Far North Region 2014 (W17–W45, 29 weeks, 2,834 cases) satisfied all criteria; at the single-district operational scale, their dominant focal health districts, Djoungolo Health District in Yaoundé (Centre, 2023, W13–W33, 21 weeks, 2,647 cases, peak 328/week) and Mogodé Health District in Mayo-Tsanaga (Far North, 2014, W17–W45, 29 weeks, 1,210 cases, peak 214/week), likewise satisfied every criterion independently (Electronic Supplementary Material S1, Table S1 and Figure S6).

Weekly integrated incidence 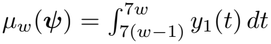 was computed via fourth-order Runge–Kutta (Δ*t* = 0.1 day, 70 substeps/week) from a quasi-equilibrium initial seed scaled by *s*_init_ *>* 0 (*z*_*A*_(0) = *Â*_1_*s*_init_*/a*_*A*_, *z*_*S*_(0) = *Â*_2_*s*_init_*/a*_*S*_, *b*_*v*_(0) = (*z*_*A*_(0) + *z*_*S*_(0))*/c*). The three illustrative generation-interval priors are Short 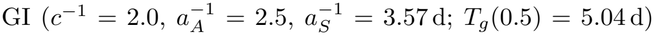, Moderate 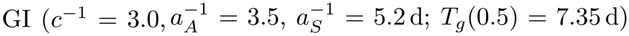, and Baseline GI (Table 4; *T*_*g*_(0.5) = 9.88 d). Full Negative Binomial negative log-likelihoods were minimized over 24 random starts using L-BFGS-B and Powell polishing. High-resolution 61-point continuation profile likelihoods for conditional ℛ_eff_(0) (at fixed *w*_*A*_ = 0.50) were interpolated at 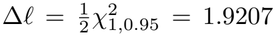. Randomized quantile residuals [29] were evaluated via Shapiro–Wilk normality and median lag-1 autocorrelation / Ljung–Box tests across 50 random draws.

## Ethics

The empirical illustration uses strictly aggregated, anonymized weekly regional and health-district cholera notification counts collected under routine public-health surveillance in Cameroon; no individual patient records or personal identifiers were accessed, and formal ethics committee approval was not required.

## Data accessibility

All simulation, symbolic/prime-field structural-audit, forward-sensitivity Fisher information, Negative Binomial Monte Carlo (*M* = 300), multi-wave waning-immunity continuation-profile, and plotting scripts together with all synthetic benchmark datasets reproducing Tables 2–5, Figures 2–5, and Electronic Supplementary Material S1 Figures S1–S5 are permanently archived and publicly accessible on Zenodo at https://doi.org/10.5281/zenodo.25082754 [34]. Electronic supplementary material is available online. The weekly regional and health-district Cameroonian cholera surveillance counts analysed in Section 6 (Table 6, Figure 6, and Electronic Supplementary Material S1 Table S1 and Figure S6) are third-party government surveillance records owned by the Ministry of Public Health of Cameroon (MINSANTE, Direction de la Lutte contre la Maladie, des Épidémies et des Pandémies [DLMEP], Yaoundé, Cameroon; https://www.minsante.cm). Under MINSANTE data-governance regulations, the authors do not hold legal redistribution rights to publish raw national surveillance files in public repositories; researchers may submit formal data-access requests directly to MINSANTE/DLMEP, and `cameroon_application.py` in the Zenodo archive documents the exact input CSV schema and fitting protocol.

## Authors’ contributions

**Myriam Djoukwe Tapi**: conceptualization, formal analysis, methodology, software, writing—original draft, writing—review and editing;

**Samuel Bowong**: conceptualization, formal analysis, methodology, supervision, validation, writing— review and editing;

**Jules Brice Tchatchueng-Mbougua**: conceptualization, data curation, formal analysis, methodology, software, supervision, validation, writing—review and editing.

All authors gave final approval for publication and agreed to be held accountable for the work performed therein.

## Conflict of interest declaration

We declare we have no competing interests.

## Funding

This work was supported by the Gates Foundation [INV-059607]. The conclusions and opinions expressed in this work are those of the author(s) alone and shall not be attributed to the Foundation. Under the grant conditions of the Foundation, a Creative Commons Attribution 4.0 License has already been assigned to the Author Accepted Manuscript version that might arise from this submission.

## Declaration of AI use

During the preparation of this article, the authors used generative artificial intelligence tools solely to assist with language editing and improvement of readability. The scientific content, study design, data analysis and interpretation of results were developed and conducted entirely by the authors. The authors take full responsibility for the content of this article.

## Notes

https://doi.org/10.5281/zenodo.25082754

### Competing Interest Statement

The authors have declared no competing interest.

## References

[1] Codeço CT. 2001 Endemic and epidemic dynamics of cholera: the role of the aquatic reservoir. BMC Infect. Dis. 1, 1. (doi:10.1186/1471-2334-1-1)

[2] Tien JH, Earn DJD. 2010 Multiple transmission pathways and disease dynamics in a waterborne pathogen model. Bull. Math. Biol. 72, 1506–1533. (doi:10.1007/s11538-010-9507-6)

[3] King AA, Ionides EL, Pascual M, Bouma MJ. 2008 Inapparent infections and cholera dynamics. Nature 454, 877–880. (doi:10.1038/nature07084)

[4] Merrell DS, Butler SM, Qadri F, Dolganov NA, Alam A, Cohen MB, Calderwood SB, Schoolnik GK, Camilli A. 2002 Host-induced epidemic spread of the cholera bacterium. Nature 417, 642–645. (doi:10.1038/nature00778)

[5] Hartley DM, Morris JG Jr, Smith DL. 2006 Hyperinfectivity: a critical element in the ability of V. cholerae to cause epidemics? PLoS Med. 3, e7. (doi:10.1371/journal.pmed.0030007)

[6] Huq A, Colwell RR. 1996 A microbiological paradox: viable but nonculturable bacteria with special reference to Vibrio cholerae. J. Food Prot. 59, 96–101. (doi:10.4315/0362-028X-59.1.96)

[7] Brouwer AF, Eisenberg MC, Love NG, Eisenberg JNS. 2019 Phenotypic variations in persistence and infectivity between and within environmentally transmitted pathogen populations impact population-level epidemic dynamics. BMC Infect. Dis. 19, 449. (doi:10.1186/s12879-019-4054-8)

[8] Ngwa MC, Liang S, Kracalik IT, Morris L, Blackburn JK, Mbam LM, Ba Pouth SFB, Teboh A, Yang Y, Arabi M, et al. 2016 Cholera in Cameroon, 2000–2012: spatial and temporal analysis at the operational (health district) and sub climate levels. PLoS Negl. Trop. Dis. 10, e0005105. (doi:10.1371/journal.pntd.0005105)

[9] Ngomtcho SCH, Akenji BM, Ndip R, Azman AS, Tayimetha YC, Guenou E, Engamba S, Okomo MCA, Lessler J, Wohl S. 2025 Continued T12 transmission and shared antibiotic resistance during 2018–2023 Vibrio cholerae outbreaks in Cameroon. PLOS Glob. Public Health 5, e0003763. (doi:10.1371/journal.pgph.0003763)

[10] Hameni Nkwayep C, Glèlè Kakaï R, Bowong S. 2024 Prediction and control of cholera outbreak: study case of Cameroon. Infect. Dis. Model. 9, 892–925. (doi:10.1016/j.idm.2024.04.009)

[11] Eisenberg MC, Robertson SL, Tien JH. 2013 Identifiability and estimation of multiple transmission pathways in cholera and waterborne disease. J. Theor. Biol. 324, 84–102. (doi:10.1016/j.jtbi.2012.12.021)

[12] Lee EC, Kelly MR Jr, Ochocki BM, Akinwumi SM, Hamre KES, Tien JH, Eisenberg MC. 2017 Model distinguishability and inference robustness in mechanisms of cholera transmission and loss of immunity. J. Theor. Biol. 420, 68–81. (doi:10.1016/j.jtbi.2017.01.032)

[13] Wallinga J, Lipsitch M. 2007 How generation intervals shape the relationship between growth rates and reproductive numbers. Proc. R. Soc. B 274, 599–604. (doi:10.1098/rspb.2006.3754)

[14] Diekmann O, Heesterbeek JAP, Roberts MG. 2010 The construction of next-generation matrices for compartmental epidemic models. J. R. Soc. Interface 7, 873–885. (doi:10.1098/rsif.2009.0386)

[15] Bani-Yaghoub M, Gautam R, Shuai Z, van den Driessche P, Ivanek R. 2012 Reproduction numbers for infections with free-living pathogens growing in the environment. J. Biol. Dyn. 6, 923–940. (doi:10.1080/17513758.2012.693206)

[16] Bellman R, Åström KJ. 1970 On structural identifiability. Math. Biosci. 7, 329–339. (doi:10.1016/0025-5564(70)90132-X)

[17] Meshkat N, Sullivant S, Eisenberg M. 2015 Identifiability results for several classes of linear compartment models. Bull. Math. Biol. 77, 1620–1651. (doi:10.1007/s11538-015-0098-0)

[18] Raue A, Kreutz C, Maiwald T, Bachmann J, Schilling M, Klingmüller U, Timmer J. 2009 Structural and practical identifiability analysis of partially observed dynamical models by exploiting the profile likelihood. Bioinformatics 25, 1923–1929. (doi:10.1093/bioinformatics/btp358)

[19] van den Driessche P, Watmough J. 2002 Reproduction numbers and sub-threshold endemic equilibria for compartmental models of disease transmission. Math. Biosci. 180, 29–48. (doi:10.1016/S0025-5564(02)00108-6)

[20] Shuai Z, van den Driessche P. 2011 Global dynamics of cholera models with differential infectivity. Math. Biosci. 234, 118–126. (doi:10.1016/j.mbs.2011.09.003)

[21] Tian JP, Wang J. 2011 Global stability for cholera epidemic models. Math. Biosci. 232, 31–41. (doi:10.1016/j.mbs.2011.04.001)

[22] Shuai Z, Tien JH, van den Driessche P. 2012 Cholera models with hyperinfectivity and temporary immunity. Bull. Math. Biol. 74, 2423–2445. (doi:10.1007/s11538-012-9759-4)

[23] Hirsch MW, Smith HL, Zhao XQ. 2001 Chain transitivity, attractivity, and strong repellors for semidynamical systems. J. Dyn. Differ. Equ. 13, 107–131. (doi:10.1023/A:1009044515567)

[24] Brauer F, Shuai Z, van den Driessche P. 2013 Dynamics of an age-of-infection cholera model. Math. Biosci. Eng. 10, 1335–1349. (doi:10.3934/mbe.2013.10.1335)

[25] Phelps M, Perner ML, Pitzer VE, Andreasen V, Jensen PKM, Simonsen L. 2018 Cholera epidemics of the past offer new insights into an old enemy. J. Infect. Dis. 217, 641–649. (doi:10.1093/infdis/jix602)

[26] Sedoglavic A. 2002 A probabilistic algorithm to test local algebraic observability in polynomial time. J. Symb. Comput. 33, 735–755. (doi:10.1006/jsco.2002.0532)

[27] Hong H, Ovchinnikov A, Pogudin G, Yap C. 2019 SIAN: software for structural identifiability analysis of ODE models. Bioinformatics 35, 2873–2874. (doi:10.1093/bioinformatics/bty1069)

[28] Dong R, Goodbrake C, Harrington HA, Pogudin G. 2023 Differential elimination for dynamical models via projections with applications to structural identifiability. SIAM J. Appl. Algebra Geom. 7, 194–235. (doi:10.1137/22M1469067)

[29] Dunn PK, Smyth GK. 1996 Randomized quantile residuals. J. Comput. Graph. Stat. 5, 236–244. (doi:10.1080/10618600.1996.10474708)

[30] Mari L, Bertuzzo E, Righetto L, Casagrandi R, Gatto M, Rodriguez-Iturbe I, Rinaldo A. 2012 Modelling cholera epidemics: the role of waterways, human mobility and sanitation. J. R. Soc. Interface 9, 376–388. (doi:10.1098/rsif.2011.0304)

[31] Eisenberg MC, Shuai Z, Tien JH, van den Driessche P. 2013 A cholera model in a patchy environment with water and human movement. Math. Biosci. 246, 105–112. (doi:10.1016/j.mbs.2013.08.003)

[32] Koelle K, Rodó X, Pascual M, Yunus M, Mostafa G. 2005 Refractory periods and climate forcing in cholera dynamics. Nature 436, 696–700. (doi:10.1038/nature03820)

[33] Posny D, Wang J. 2014 Modelling cholera in periodic environments. J. Biol. Dyn. 8, 1–19. (doi:10.1080/17513758.2014.896482)

[34] Djoukwe Tapi M, Bowong S, Tchatchueng-Mbougua JB. 2026 Code and synthetic benchmark datasets for: Excretion kernels, structural symmetries and practical identifiability of asymptomatic transmission in environmental cholera models. Zenodo. (doi:10.5281/zenodo.25082754)

