## Supplementary Materials for "Excretion kernels, structural symmetries and practical identifiability of asymptomatic transmission in environmental cholera models"

### Electronic Supplementary Material (S1)


#### S1 Supporting dynamical illustrations and matched model hierarchy

Figures S1–S4 illustrate the baseline testbed dynamics of Table 4 in the main text ($\beta = 0.45\,\mathrm{day}^{-1}$, $\mathcal{R}_0 = 7.9383$, initial state $(499990, 5, 5, 0, 100, 0)$), the threshold exchange at $\mathcal{R}_0 = 1$, and the matched hierarchy $\mathrm{H}_1$–$\mathrm{H}_3$ of Remark 1 (generated by `simulations_paper1.R` and `structural_checks_paper1.R`). Because Theorem S6 in Section S4 below establishes global asymptotic stability of the unique endemic equilibrium $E^*$ analytically across all $\mathcal{R}_0 > 1$ via a Volterra Lyapunov function, local eigenvalue stability is implied globally (and verified numerically to $\max \mathrm{Re}\,\lambda(J(E^*)) = -4.0 \times 10^{-5}\,\mathrm{day}^{-1}$ at baseline).

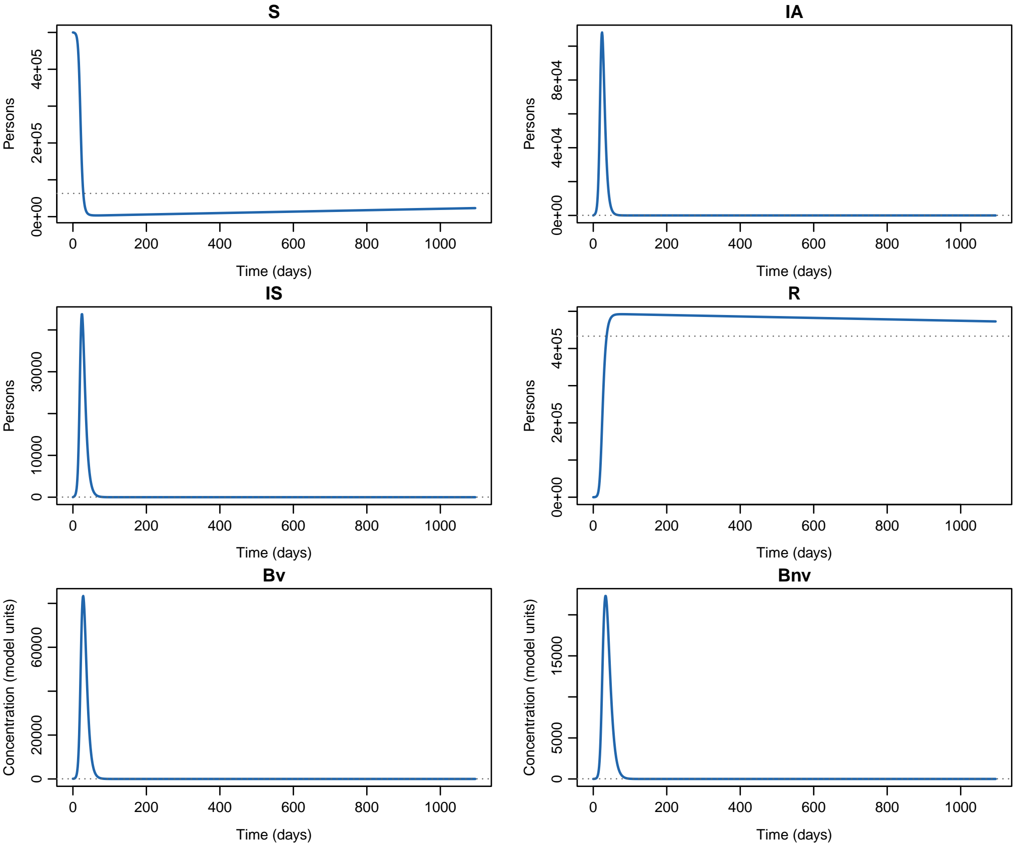


Figure S1: Dynamical testbed trajectories ($\mathcal{R}_0 = 7.9383$, Table 4 of the main text) over 1095 days. Dotted lines denote the globally asymptotically stable endemic equilibrium $E^*$ (Theorem S6), approached on the slow demographic timescale $\mu = 4 \times 10^{-5}\,\mathrm{day}^{-1}$.

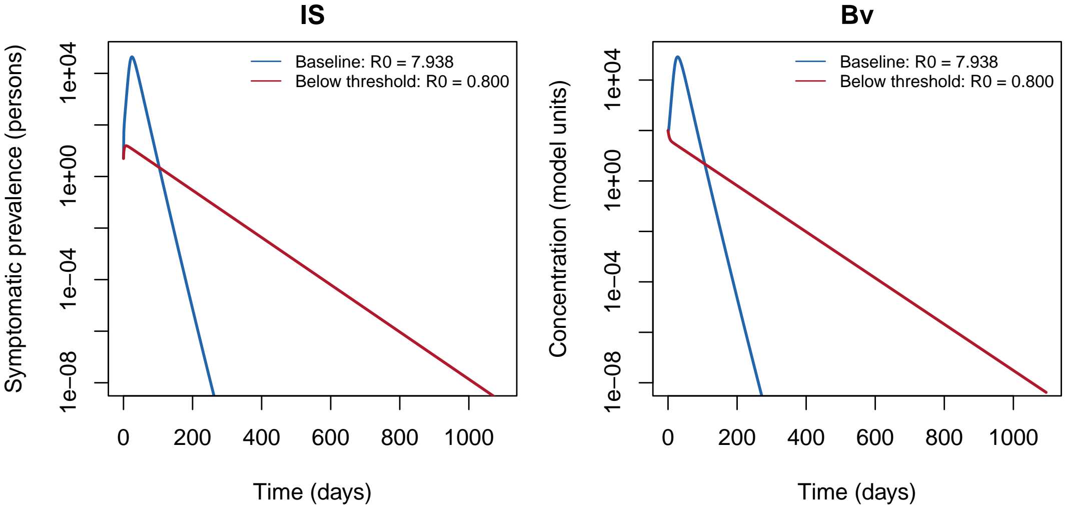


Figure S2: Transient symptomatic prevalence $I_S(t)$ and infectious reservoir $B_v(t)$ for baseline ($\mathcal{R}_0 = 7.9383$) versus subthreshold ($\mathcal{R}_0 = 0.800$) testbed runs.

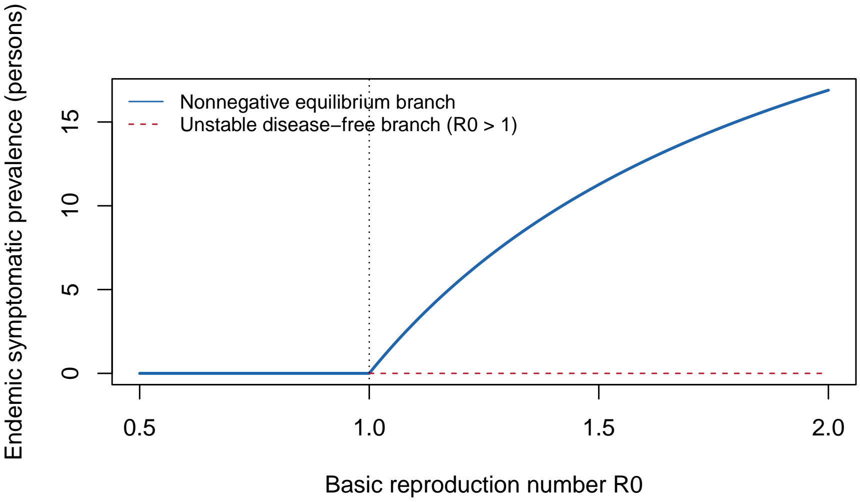



Figure S3: Nonnegative equilibrium branch for $I_S^*$ as $\beta$ varies, illustrating the forward transcritical threshold exchange at $\mathcal{R}_0 = 1$ (Theorems S3–S6).

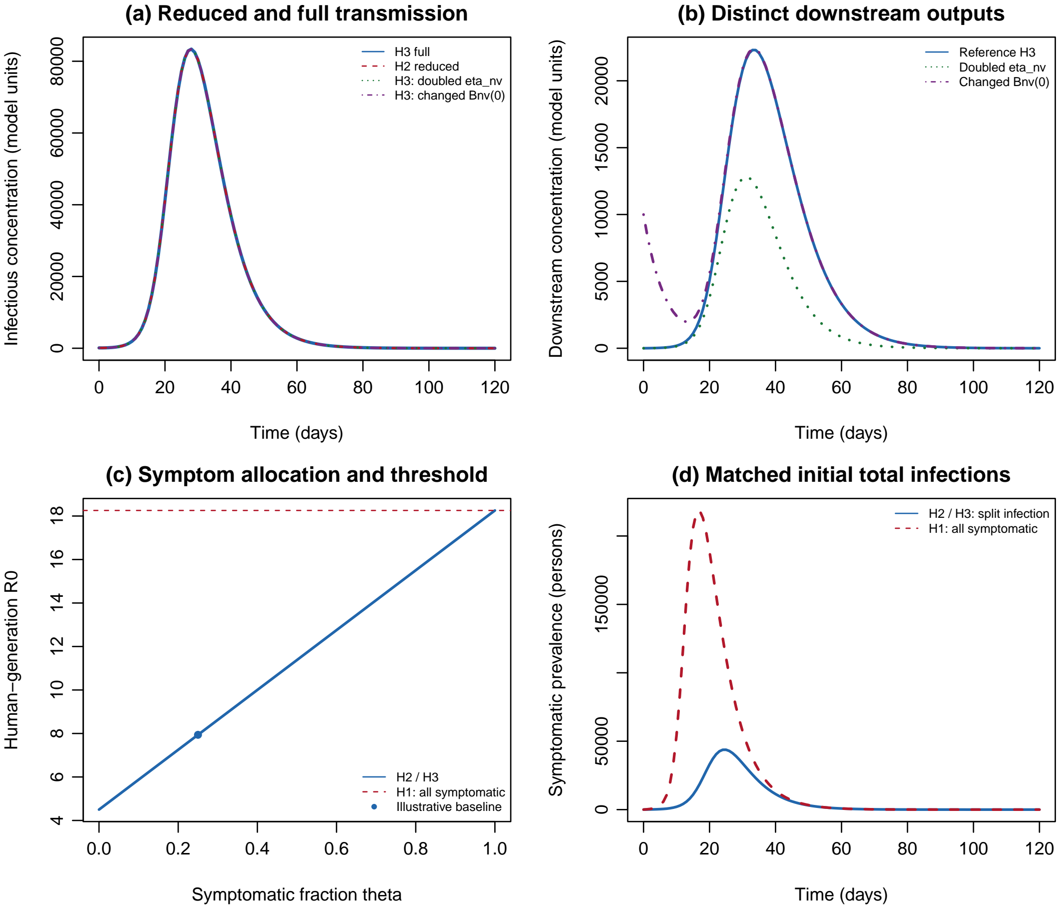



Figure S4: Matched model hierarchy $H_1$–$H_3$ (Proposition 1 and Remark 1 of the main text). (a) Coincident $B_v(t)$ trajectories under reduced ($H_2$) and downstream-perturbed ($H_3$) models verify downstream neutrality of $B_{nv}$. (b) Divergent downstream trajectories $B_{nv}(t)$. (c) Linear dependence of $\mathcal{R}_0$ on $\theta$. (d) Symptomatic prevalence in all-symptomatic $H_1$ versus split-infection $H_2/H_3$.

### S2 Local sensitivity elasticities of $\mathcal{R}_0$

For any positive parameter $\vartheta$, define the normalized sensitivity (elasticity) index $\Upsilon_\vartheta = (\vartheta/\mathcal{R}_0)\,\partial\mathcal{R}_0/\partial\vartheta$. Differentiating Eq. (4) of the main text yields

$$
\begin{aligned}
\Upsilon_\beta &= \Upsilon_\Lambda = 1, & \Upsilon_K &= -1, & \Upsilon_{\xi_A} &= w_A, & \Upsilon_{\xi_S} &= w_S, \\
\Upsilon_\eta &= -\frac{\eta}{c}, & \Upsilon_\rho &= -\frac{\rho}{c}, & \Upsilon_{\gamma_A} &= -w_A \frac{\gamma_A}{a_A}, & \Upsilon_{\gamma_S} &= -w_S \frac{\gamma_S}{a_S}, \\
\Upsilon_\delta &= -w_S \frac{\delta}{a_S}, & \Upsilon_{\eta_{nv}} &= 0,
\end{aligned}
$$

together with $\Upsilon_\theta = (\theta/Q)(\xi_S/a_S - \xi_A/a_A)$ and $\Upsilon_\mu = -1 - (\mu/Q)\big((1-\theta)\xi_A/a_A^2 + \theta\xi_S/a_S^2\big)$. At the Table 4 baseline, $\Upsilon_\theta = 0.4332$ and $\Upsilon_\mu = -1.00024$; Figure S5 confirms exact agreement with central finite differences.

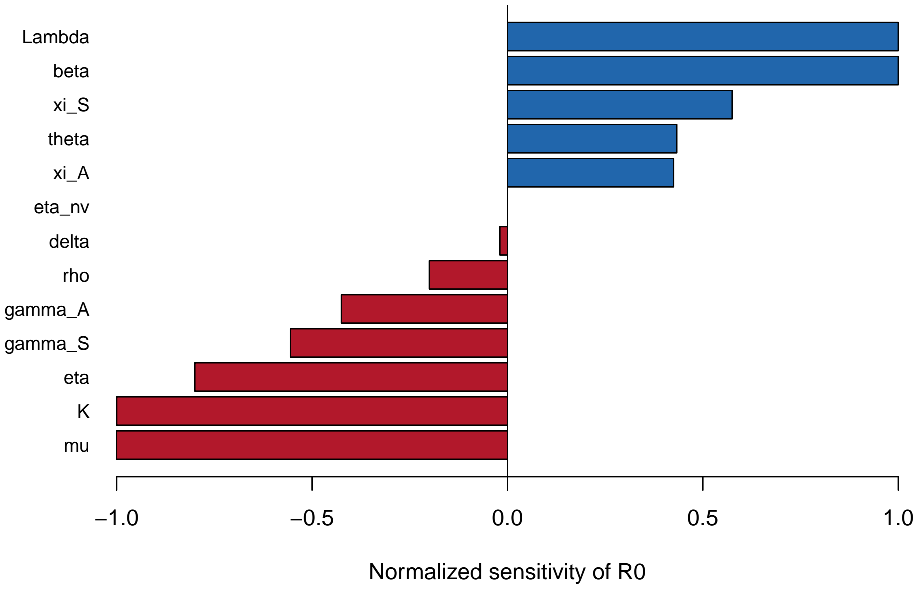


Figure S5: Local elasticities of $\mathcal{R}_0$ at the Table 4 baseline, verifying $\Upsilon_{\eta_{nv}} = 0$ (downstream neutrality) and $\Upsilon_\eta + \Upsilon_\rho = -1$.

### S3 Focal health-district sensitivity analysis in Cameroon

To verify that the flat profile likelihoods of $w_A$ ($\Delta\text{NLL} < 0.01$) and generation-interval sensitivity reported at the regional scale in Section 6 of the main text are not artifacts of summing asynchronous district sub-epidemics across administrative regions, we applied the identical screening and Negative Binomial fitting protocol (`cameroon_application.py`, `plot_waning_and_focal.R`) to the single dominant focal health district of each outbreak:

1. **Djoungolo Health District (urban Yaoundé, Centre Region, 2023):** epidemiological weeks 13–33 (21 consecutive non-zero weeks, 2,647 suspected cases, peak 328/week [12.4% of wave total]).

2. **Mogodé Health District (Mayo-Tsanaga, Far North Region, 2014):** epidemiological weeks 17–45 (29 consecutive non-zero weeks, 1,210 suspected cases, peak 214/week [17.7% of wave total]).

Table S1 and Figure S6 show that all inferential conclusions hold identically at the operational single-district scale: freeing $w_A$ yields $\Delta\text{NLL} \leq 0.002$ ($\Delta\text{AIC} = +2.00$), $\hat{r}_{\text{eff}}$ is invariant across priors, conditional $\widehat{\mathcal{R}_{\text{eff}}}(0)$ shifts substantially with $T_g$, and isolating Mogodé from the W26 spillover into adjacent Hina Health District increases $\hat{\phi}$ from 4.38 (regional aggregate) to 11.69–13.31 while preserving $\hat{r}_{\text{eff}} = 0.070\text{–}0.071\,\text{day}^{-1}$ and $\widehat{\mathcal{R}_{\text{eff}}}(0)$ within 2%.

Table S1: Focal health-district replication of the reduced observable ODE fits across three illustrative generation-interval priors (fixed $w_A = 0.50$; sensitivity range across $w_A \in [0, 1]$ shown). Across both districts and all priors, freeing $w_A$ yields virtually zero log-likelihood gain ($\Delta\text{NLL} = \text{NLL}_{1\text{p}} - \text{NLL}_{2\text{p}} \leq 0.002$).

| **Prior** | $T_g$ **(d)** | **NLL** | $\hat{\phi}$ | $\hat{r}_{\text{eff}}$ **($\text{d}^{-1}$, 95% CI)** | $T_d$ | **Cond.** $\widehat{\mathcal{R}_{\text{eff}}}(0)$ **(95% CI)** | $w_A \in [0, 1]$ | $\Delta\text{NLL}$ | $\hat{\rho}_1$ ($p_{\text{LB}}$) |
|---|---|---|---|---|---|---|---|---|---|
| *Djoungolo Health District (urban Yaoundé, Centre, 2023; W13–W33, 21 consecutive weeks, $N = 2{,}647$ cases)* | | | | | | | | | |
| Short GI | 5.04 | 100.47 | 6.87 | 0.132 [0.070, 0.207] | 5.3 d | 1.77 [1.38, 2.29] | 1.68–1.86 | 0.002 | $-0.50$ (0.01) |
| Moderate GI | 7.35 | 100.50 | 6.84 | 0.133 [0.072, 0.209] | 5.2 d | 2.20 [1.59, 3.08] | 2.05–2.37 | $< 0.001$ | $-0.50$ (0.01) |
| Baseline GI | 9.88 | 100.56 | 6.80 | 0.134 [0.073, 0.210] | 5.2 d | 2.73 [1.85, 4.08] | 2.56–2.92 | $< 0.001$ | $-0.49$ (0.02) |
| *Mogodé Health District (Mayo-Tsanaga, Far North, 2014; W17–W45, 29 consecutive weeks, $N = 1{,}210$ cases)* | | | | | | | | | |
| Short GI | 5.04 | 98.55 | 11.69 | 0.070 [0.043, 0.099] | 10.0 d | 1.38 [1.23, 1.56] | 1.34–1.42 | $< 0.001$ | $+0.19$ (0.29) |
| Moderate GI | 7.35 | 98.32 | 12.29 | 0.070 [0.045, 0.099] | 9.9 d | 1.58 [1.36, 1.85] | 1.51–1.66 | $< 0.001$ | $+0.18$ (0.31) |
| Baseline GI | 9.88 | 97.93 | 13.31 | 0.071 [0.051, 0.098] | 9.7 d | 1.82 [1.57, 2.19] | 1.75–1.91 | $< 0.001$ | $+0.17$ (0.34) |

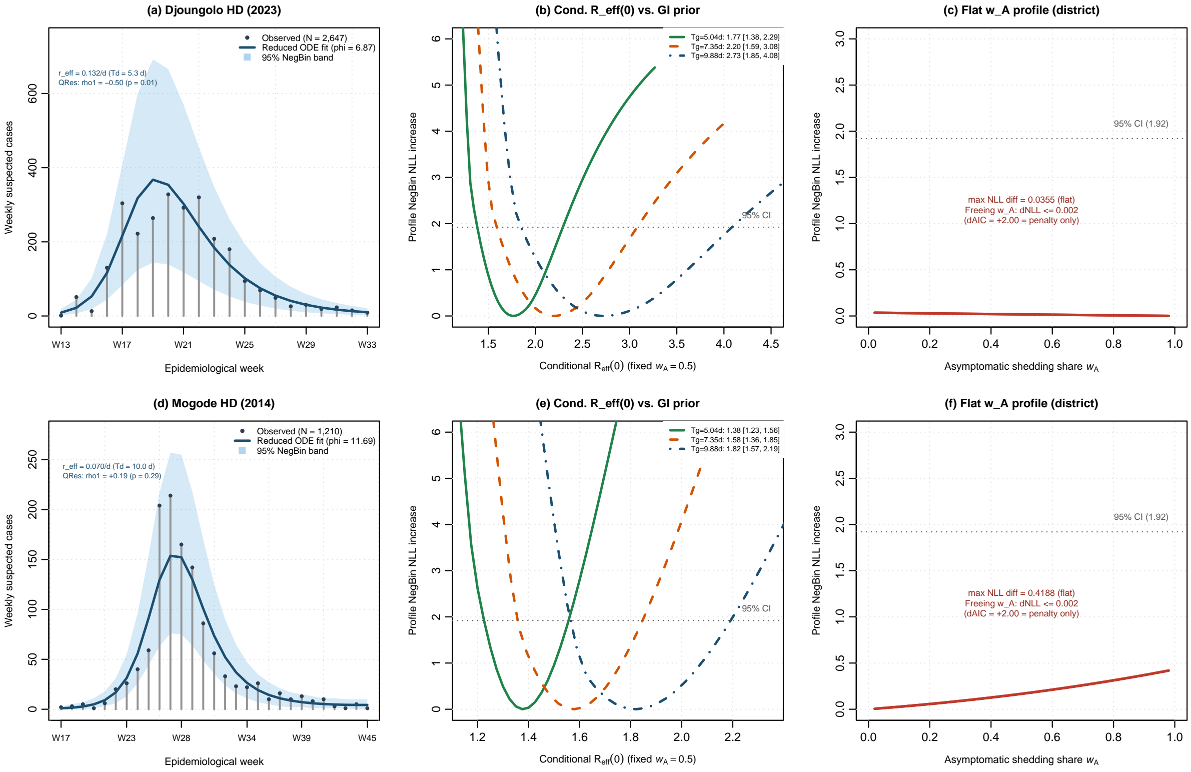


Figure S6: Focal health-district replication on Djoungolo Health District (Yaoundé, 2023; top row, panels a–c) and Mogodé Health District (Far North, 2014; bottom row, panels d–f). (a, d) Observed weekly district counts, Short-GI NegBin fit ($w_A = 0.50$), and 95% predictive band. (b, e) Conditional $\mathcal{R}_{\text{eff}}(0)$ profile likelihoods across the three illustrative generation-interval priors. (c, f) Flat profile likelihoods for $w_A \in [0.02, 0.98]$ ($\Delta\text{NLL} \leq 0.002$).

### S4 Supporting dynamical results and complete proofs

This section establishes well-posedness, next-generation conventions, and global threshold stability of baseline system (1) of the main text (summarized in Section 2.2 of the main text, using the shorthand $a_A = \mu + \gamma_A$, $a_S = \mu + \delta + \gamma_S$, $c = \eta + \rho$, $S^0 = \Lambda/\mu$, $Q = (1-\theta)\xi_A/a_A + \theta\xi_S/a_S$, and $\mathcal{R}_0 = \beta S^0 Q/(Kc)$ from Eqs. (2)–(4) of the main text).

**Theorem S1** (Local existence and uniqueness)**.** *For every $X(0) \in \mathbb{R}_+^6$, baseline system (1) of the main text admits a unique local solution $X(t) \in C^1\big([0, T_{\max}), \mathbb{R}_+^6\big)$.*

*Proof.* Since $K > 0$, $B_v \mapsto B_v/(K + B_v)$ is $C^1$ on $\{B_v > -K\}$, so the vector field is locally Lipschitz on an open neighbourhood of $\mathbb{R}_+^6$. □

**Lemma S1** (Positivity)**.** *If $X(0) \in \mathbb{R}_+^6$, then $X(t) \in \mathbb{R}_+^6$ for all $t \in [0, T_{\max})$.*

*Proof.* On each boundary face of $\mathbb{R}_+^6$ with other coordinates nonnegative, $\dot{S}|_{S=0} = \Lambda > 0$, $\dot{I}_A|_{I_A=0} = (1-\theta)\beta S B_v/(K + B_v) \geq 0$, $\dot{I}_S|_{I_S=0} = \theta\beta S B_v/(K + B_v) \geq 0$, $\dot{R}|_{R=0} = \gamma_A I_A + \gamma_S I_S \geq 0$, $\dot{B}_v|_{B_v=0} = \xi_A I_A + \xi_S I_S \geq 0$, and $\dot{B}_{nv}|_{B_{nv}=0} = \rho B_v \geq 0$. Hence $\mathbb{R}_+^6$ is positively invariant. □

**Theorem S2** (Boundedness and global existence)**.** *Every solution of system (1) of the main text with $X(0) \in \mathbb{R}_+^6$ remains uniformly bounded and exists globally in $C^1\big([0, \infty), \mathbb{R}_+^6\big)$.*

*Proof.* Summing the human equations gives $\dot{N} = \Lambda - \mu N - \delta I_S \leq \Lambda - \mu N$, so $N(t) \leq N_{\max} := \max\{N(0), S^0\}$ and $\limsup_{t\to\infty} N(t) \leq S^0$. Sequential comparison yields $B_v(t) \leq B_{v,\max} := \max\{B_v(0), (\xi_A + \xi_S)N_{\max}/c\}$ and $B_{nv}(t) \leq B_{nv,\max} := \max\{B_{nv}(0), \rho B_{v,\max}/\eta_{nv}\}$, so every orbit remains in a compact positively invariant box and $T_{\max} = \infty$. □

**Proposition S1** (Comparison of next-generation conventions)**.** *With $q = \beta S^0/K$, placing new human infections in $F$ and shedding plus removals in $V$ gives $\mathcal{R}_0^{\text{human}} = \operatorname{spr}(FV^{-1}) = qQ/c = \mathcal{R}_0$. Placing shedding into $F_{\text{split}}$ with $V_{\text{split}} = \operatorname{diag}(a_A, a_S, c)$ preserves $F_{\text{split}} - V_{\text{split}} = F - V$ and yields $\mathcal{R}_0^{\text{split}} = \operatorname{spr}(F_{\text{split}}V_{\text{split}}^{-1}) = \sqrt{\mathcal{R}_0^{\text{human}}}$.*

*Proof.* Direct expansion gives $\det(zI - F_{\text{split}}V_{\text{split}}^{-1}) = z(z^2 - qQ/c)$, so $\operatorname{spr}(F_{\text{split}}V_{\text{split}}^{-1}) = \sqrt{qQ/c} = \sqrt{\mathcal{R}_0}$. □

**Theorem S3** (Local stability of $E_0$)**.** *The disease-free equilibrium $E_0 = (S^0, 0, 0, 0, 0, 0)$ is locally asymptotically stable if $\mathcal{R}_0 < 1$ and unstable if $\mathcal{R}_0 > 1$.*

*Proof.* Ordering states as $(I_A, I_S, B_v, S, R, B_{nv})$ puts the Jacobian at $E_0$ in block-triangular form with diagonal blocks $F - V$ and $\operatorname{diag}(-\mu, -\mu, -\eta_{nv})$. Since $F \geq 0$ and $V$ is a nonsingular $M$-matrix, the spectral bound of $F - V$ has the sign of $\mathcal{R}_0 - 1$ [1]. □

**Theorem S4** (Global attractivity and stability of $E_0$ in $\mathbb{R}_+^6$)**.** *If $\mathcal{R}_0 \leq 1$, then $E_0$ is globally attractive in $\mathbb{R}_+^6$. Moreover, $E_0$ is globally asymptotically stable in $\mathbb{R}_+^6$ for $\mathcal{R}_0 < 1$, and Lyapunov stable relative to $\Omega_0 = \{X \in \mathbb{R}_+^6 : N \leq S^0\}$ for $\mathcal{R}_0 = 1$.*

*Proof.* By Theorem S2, every forward orbit is precompact, so its $\omega$-limit set $\omega(X(0))$ is nonempty, compact, invariant, and internally chain transitive [2], and satisfies $\omega(X(0)) \subseteq \Omega_0 = \{X \in \mathbb{R}_+^6 : N \leq S^0\}$. Define $L(X) = (\xi_A/a_A)I_A + (\xi_S/a_S)I_S + B_v$. Along solutions of system (1) of the main text,

$$\dot{L} = c\left(\mathcal{R}_0 \frac{S}{S^0}\frac{K}{K + B_v} - 1\right)B_v \leq 0 \qquad \text{on } \Omega_0,$$

with $\dot{L} = 0$ on $\Omega_0$ iff $B_v = 0$. Pick $x_* \in \omega(X(0))$ maximizing $L$ on $\omega(X(0))$. Because $\omega(X(0))$ is invariant, the full orbit through $x_*$ lies in $\omega(X(0)) \subseteq \Omega_0$; moving backward in time, $L$ is non-decreasing yet bounded above by $L(x_*)$, so $L$ is constant along it. Hence $\dot{L} = 0$, forcing $B_v \equiv 0$, $\xi_A I_A + \xi_S I_S \equiv 0$, and $L(x_*) = 0$. Thus $\omega(X(0)) \subseteq \mathcal{M}_0 := \{X \in \Omega_0 : I_A = I_S = B_v = 0\}$. On $\mathcal{M}_0$, system (1) reduces to $\dot{S} = \Lambda - \mu S$, $\dot{R} = -\mu R$, $\dot{B}_{nv} = -\eta_{nv}B_{nv}$, for which $\{E_0\}$ is a global attractor. Because $\omega(X(0)) \subseteq \mathcal{M}_0$ is compact and internally chain transitive, [2, Theorem 3.1 and Theorem 3.2] (see also [3]) force $\omega(X(0)) = \{E_0\}$, proving global attractivity in $\mathbb{R}_+^6$. Combining this with Theorem S3 gives global asymptotic stability for $\mathcal{R}_0 < 1$, and at $\mathcal{R}_0 = 1$, $L$ yields Lyapunov stability relative to $\Omega_0$. □

**Theorem S5** (Existence and uniqueness of the endemic equilibrium)**.** *System (1) of the main text admits a positive endemic equilibrium $E^*$ if and only if $\mathcal{R}_0 > 1$, and it is unique:*

$$
\begin{aligned}
S^* &= \frac{cK + Q\Lambda}{Q(\beta + \mu)}, & B_v^* &= \frac{\mu K}{\beta + \mu}(\mathcal{R}_0 - 1), & I_A^* &= \frac{(1 - \theta)cB_v^*}{a_A Q}, \\
I_S^* &= \frac{\theta c B_v^*}{a_S Q}, & R^* &= \frac{\gamma_A I_A^* + \gamma_S I_S^*}{\mu}, & B_{nv}^* &= \frac{\rho B_v^*}{\eta_{nv}}.
\end{aligned}
\tag{S1}
$$

*Proof.* Setting $\phi^* = \beta B_v^*/(K + B_v^*) \in (0, \beta)$ and solving $\dot{X} = 0$ gives $S^* = \Lambda/(\mu + \phi^*)$, $I_A^* = (1 - \theta)\phi^* S^*/a_A$, $I_S^* = \theta\phi^* S^*/a_S$, and $B_v^* = Q\phi^* S^*/c$. Combining with $B_v^* = K\phi^*/(\beta - \phi^*)$ yields $\phi^* = \mu K c(\mathcal{R}_0 - 1)/(Kc + \Lambda Q) \in (0, \beta)$ iff $\mathcal{R}_0 > 1$, giving (S1). $\square$

**Theorem S6** (Global asymptotic stability of $E^*$)**.** *If $\mathcal{R}_0 > 1$, then $E^*$ is globally asymptotically stable in $\mathcal{D}_+ = \{X \in \mathbb{R}_+^6 : I_A + I_S + B_v > 0\}$ (cf. [4, 5, 6]).*

*Proof.* Any trajectory starting in $\mathcal{D}_+$ enters $\text{int}(\mathbb{R}_+^4)$ for the closed transmission core $(S, I_A, I_S, B_v)$. Define the positive-definite Volterra Lyapunov function

$$
\begin{aligned}
V = {} & \left(S - S^* - S^* \ln \frac{S}{S^*}\right) + k_A \left(I_A - I_A^* - I_A^* \ln \frac{I_A}{I_A^*}\right) \\
& + k_S \left(I_S - I_S^* - I_S^* \ln \frac{I_S}{I_S^*}\right) + k_z \left(B_v - B_v^* - B_v^* \ln \frac{B_v}{B_v^*}\right),
\end{aligned}
$$

with $k_A = \xi_A/(a_A Q)$, $k_S = \xi_S/(a_S Q)$, and $k_z = 1/Q$. Setting $f(B_v) = B_v/(K + B_v)$, $u^* = \beta S^* f(B_v^*)$, $X = S/S^*$, $a = I_A/I_A^*$, $s = I_S/I_S^*$, $Z = B_v/B_v^*$, $h = f(B_v)/f(B_v^*)$, $\zeta = h/Z = (K + B_v^*)/(K + B_v)$, and $m = K/B_v^*$, differentiation and the equilibrium identities yield

$$
\dot{V} = -\mu \frac{(S - S^*)^2}{S} + u^* \left[ w_A \left(3 - \frac{1}{X} - \frac{Xh}{a} - \frac{a}{Z}\right) + w_S \left(3 - \frac{1}{X} - \frac{Xh}{s} - \frac{s}{Z}\right) + (h - Z) \right].
$$

Applying AM–GM to $(1/X, Xh/a, a/Z)$ and $(1/X, Xh/s, s/Z)$ and using $h - Z = m(2 - \zeta - 1/\zeta) + (1 - 1/\zeta)$ gives

$$
\dot{V} \leq -\mu \frac{(S - S^*)^2}{S} + u^* \left[ m \left(2 - \zeta - \frac{1}{\zeta}\right) + \left(4 - 3\zeta^{1/3} - \frac{1}{\zeta}\right) \right] \leq 0,
$$

with equality iff $(S, I_A, I_S, B_v) = (S^*, I_A^*, I_S^*, B_v^*)$. LaSalle's invariance principle [7] and asymptotically autonomous convergence for $R$ and $B_{nv}$ [3, 8] conclude the proof. $\square$

### References


[1] van den Driessche P, Watmough J. 2002 Reproduction numbers and sub-threshold endemic equilibria for compartmental models of disease transmission. *Math. Biosci.* **180**, 29–48. (doi:10.1016/S0025-5564(02)00108-6)

[2] Hirsch MW, Smith HL, Zhao XQ. 2001 Chain transitivity, attractivity, and strong repellors for semidynamical systems. *J. Dyn. Differ. Equ.* **13**, 107–131. (doi:10.1023/A:1009044515567)

[3] Thieme HR. 1992 Convergence results and a Poincaré–Bendixson trichotomy for asymptotically autonomous differential equations. *J. Math. Biol.* **30**, 755–763. (doi:10.1007/BF00173267)

[4] Shuai Z, van den Driessche P. 2011 Global dynamics of cholera models with differential infectivity. *Math. Biosci.* **234**, 118–126. (doi:10.1016/j.mbs.2011.09.003)

[5] Tian JP, Wang J. 2011 Global stability for cholera epidemic models. *Math. Biosci.* **232**, 31–41. (doi:10.1016/j.mbs.2011.04.001)

[6] Shuai Z, Tien JH, van den Driessche P. 2012 Cholera models with hyperinfectivity and temporary immunity. *Bull. Math. Biol.* **74**, 2423–2445. (doi:10.1007/s11538-012-9759-4)

[7] LaSalle JP. 1976 *The Stability of Dynamical Systems*. Philadelphia, PA: Society for Industrial and Applied Mathematics.

[8] Thieme HR. 2003 *Mathematics in Population Biology*. Princeton, NJ: Princeton University Press.
